# Impact of Short-Term Dietary Transitions on Faecal Bacterial Communities in Indigenous Dangi Cattle

**DOI:** 10.64898/2026.11.30.770100

**Authors:** Soham Majumdar, Tapaja Mandal, Tapan Khatua, Yash Pal

## Abstract

Dietary composition influences gastrointestinal bacterial communities and their functional potential for nutrient fermentation. Characterising these responses in indigenous cattle can inform breed-specific nutritional strategies. This study investigated faecal bacterial responses to contrasting diets in Dangi (*Bos indicus*) cattle using a 3 × 3 Latin-square crossover design. Three non-lactating cows received regular (R), high-concentrate (HC), and high-forage (HF) diets across three seven-day periods. Faecal samples collected at the beginning and end of each period underwent 16S rRNA gene sequencing, yielding 17 libraries for analysis. No detectable differences in alpha diversity were observed among diets, and 90 of 223 genus-level labels were detected under all three treatments. Despite this overlap, genus-level models identified an association between HC feeding and *Phascolarctobacterium* (q < 0.25). Experimental period explained more variation in community composition than diet, underscoring the importance of temporal effects when interpreting short-term dietary responses. Predicted functional profiles (PICRUSt2) likewise varied more with period than with diet; HC feeding was associated with higher predicted abundances of pentose-degradation and menaquinone-biosynthesis pathways (q < 0.25), which require confirmation by direct functional measurements. Haematological parameters were summarised descriptively. These pilot findings identify candidate genus-level dietary associations in Dangi cattle. The results provide a foundation for investigating nutritional responsiveness in this indigenous breed. Larger cohorts, longer adaptation periods, absolute bacterial quantification, and direct measurements of ruminal and faecal fermentation are needed to establish the reproducibility and functional significance of these associations.

## 1. Introduction

In cattle, ruminal fermentation supplies most absorbable energy (Russell and Rychlik 2001), but resistant starch, hemicellulose, pectin, and other incompletely digested carbohydrates can reach the hindgut, where they sustain a dense microbial community. Fermentation in this compartment may recover residual dietary energy and influence host nutrient use, although its magnitude depends on diet composition, feed processing, passage rate, and animal physiology (Gressley et al. 2011; Huntington 1997; Kim et al. 2014; Mao et al. 2015). Characterizing the microbial communities of the distal gastrointestinal tract is therefore necessary for a whole-tract understanding of carbohydrate fermentation and nutrient salvage.

Faecal sampling offers a repeatable, non-invasive approach to profiling microbial communities associated with the distal gastrointestinal tract (Kim et al. 2014). The faecal matrix contains residual digesta, sloughed epithelial cells, endogenous mucins, and microbial biomass originating predominantly from the distal intestine and colon (Gressley et al. 2011; Holman and Gzyl 2019). This ecosystem differs substantially from the rumen in substrate availability, fluid turnover, dry-matter concentration, buffering capacity, epithelial transport, and local host-microbe interactions (Michelland et al. 2009). Although faecal communities should not be interpreted as direct proxies for ruminal microbiota, they provide a practical window into microbial responses within the terminal gastrointestinal tract. Profiling faecal bacterial dynamics during nutritional transitions may therefore reveal how distal microbial communities respond to changes in the type and quantity of dietary substrates escaping foregut digestion.

The forage-to-concentrate ratio is a major determinant of dietary energy density, ruminal fermentation characteristics, digesta passage, and the quantity of fermentable substrate that may reach the lower gastrointestinal tract. Increased concentrate provision can raise starch delivery to the hindgut, whereas forage-rich diets provide more structurally complex carbohydrates and promote rumination and salivary buffering (Flint et al. 2008; Huntington 1997; Mao et al. 2015). Although these effects are well described in taurine cattle (Gressley et al. 2011; Plaizier et al. 2008, 2017), their consequences for faecal bacterial communities in tropical zebu cattle remain unclear. Dangi cattle, an indigenous *Bos indicus* breed adapted to heterogeneous forage resources and low-input production systems, provide a relevant but under-studied model for examining these responses.

Previous studies in taurine cattle have identified associations between ruminal microbial features and residual feed intake (RFI), and some reports have suggested that faecal bacterial profiles may provide non-invasive indicators of feed-efficiency status at the herd level (Brooke et al. 2019; Carberry et al. 2012; Clemmons et al. 2019; Myer et al. 2015; Shabat et al. 2016). Whether similar relationships occur in indigenous zebu cattle remains uncertain. In parallel, haematological profiling can provide supportive information on general physiological status during dietary challenge, although it does not directly diagnose hindgut acidosis or systemic inflammation (George et al. 2010; Roland et al. 2014; Wood and Quiroz-Rocha 2010).

We therefore evaluated faecal bacterial composition, predicted functional potential, haematological indices, and feed intake in Dangi cows exposed to regular, high-concentrate, and high-forage diets in a balanced 3 × 3 Latin-square crossover design. We hypothesised that short-term dietary transitions would preserve overall faecal diversity while selectively altering diet-responsive taxa; that high-concentrate feeding would enrich taxa and predicted pathways associated with readily fermentable carbohydrate and succinate-to-propionate metabolism; and that individual animal identity and experimental period would contribute substantially to community variation. Associations between faecal phyla and haematological indices were examined as exploratory secondary outcomes.

## 2. Material and Methods

### 2.1 Ethical Statement

All procedures were approved by the Institutional Animal Ethics Committee of the National Institute of Animal Biotechnology, Hyderabad, India (IAEC/NIAB/2024/24/YP), and conducted in accordance with CPCSEA guidelines. Rectal faecal samples were collected without sedation or chemical restraint.

### 2.2 Animals, Experimental Facility, and Housing

Three clinically healthy, multiparous, non-pregnant, non-lactating Dangi cows (*Bos indicus*), designated C1-C3, were enrolled after veterinary examination and a seven-day acclimatization period. Mean initial body weight was 230 ± 20 kg and mean body condition score was 2.75 ± 0.25. Animals were housed at the Large Animal Facility of NIAB, Hyderabad, India. Grazing was not permitted during the experimental periods, and water was available ad libitum.

### 2.3 Diets and experimental design

A 3 × 3 Latin-square crossover design was used, with each cow receiving each dietary treatment once across three experimental periods (Table 1; Cochran and Cox 1957; Tempelman 2004). The periods ran from July to August 2023 and were separated by recovery periods during which all cows received the regular diet twice daily and were allowed to graze. Faecal samples were collected in the month of and August 2023. The treatments comprised a regular diet (R), a high-concentrate diet (HC), and a high-forage diet (HF), formulated to forage-to-concentrate ratios of approximately 60:40, 32:68, and 75:25 on a dry-matter (DM) basis (Table 2) and offered in fixed as-fed amounts in two equal meals (Table S1). Maintenance energy and protein provision was evaluated against ICAR recommendations for cattle (ICAR 2013).

**Table 1.**
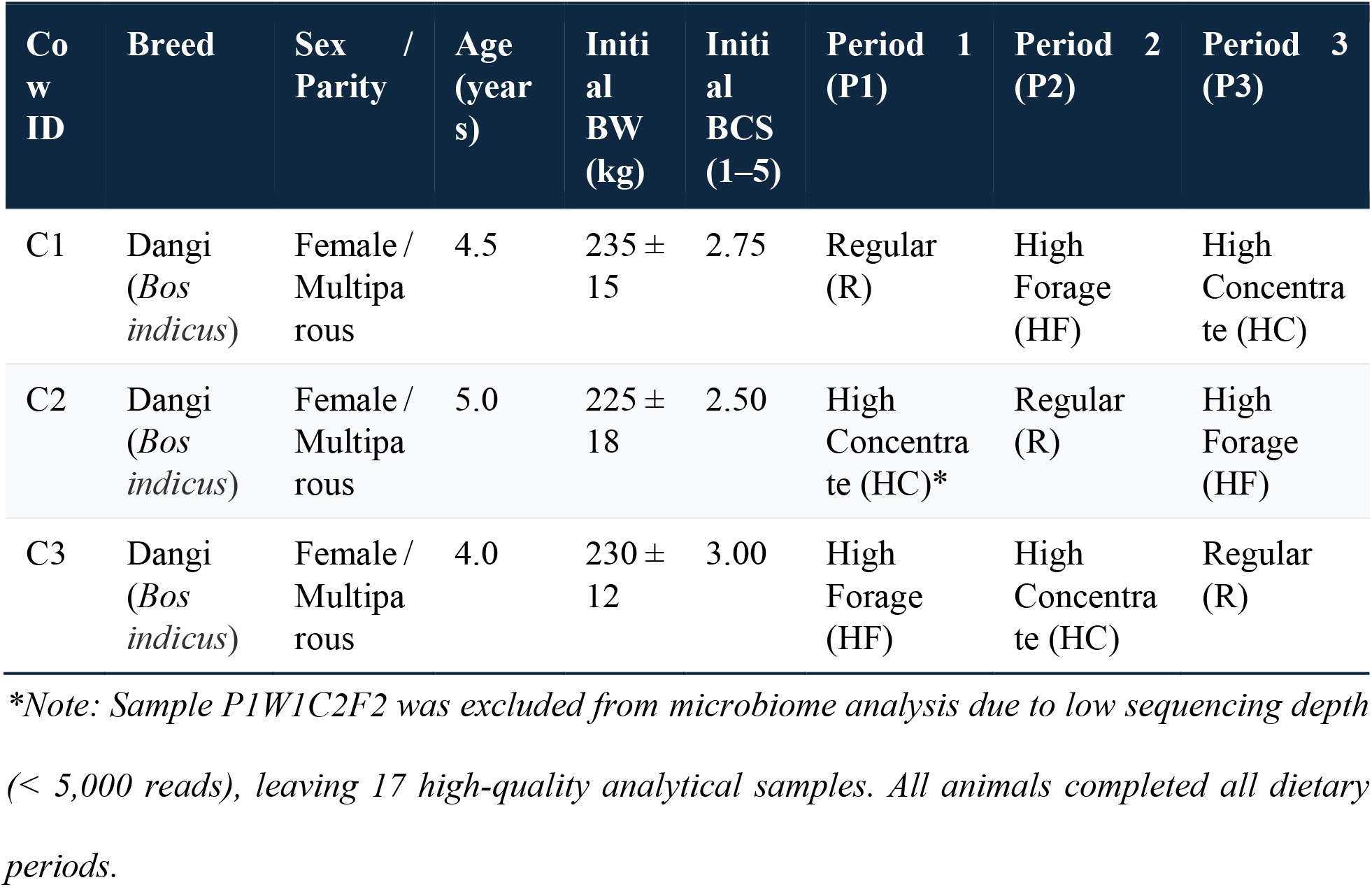
Animal baseline characteristics and balanced 3 × 3 Latin square crossover experimental schedule.

**Table 2.** Ingredient and chemical composition of the experimental diets (dry-matter basis)

| **Item** | **Regular (R)** | **High concentrate (HC)** | **High forage (HF)** |
|---|---|---|---|
| *Ingredients, % of DM* |  |  |  |
| Napier grass | 17.0 | 9.4 | 21.4 |
| Chopped sorghum stems and leaves (kutti) | 42.0 | 22.6 | 53.5 |
| Toor bran | 15.0 | 25.4 | 9.4 |
| Wheat bran | 15.0 | 25.4 | 9.4 |
| Maize bran | 10.0 | 16.9 | 6.1 |
| Forage:concentrate ratio | 60:40 | 32:68 | 75:25 |
| *Chemical composition, % of DM* |  |  |  |
| Dry matter of dried samples (%) | 78.47 | 85.43 | 75.56 |
| Crude protein | 8.65 | 11.25 | 7.30 |
| Ether extract | 2.11 | 2.60 | 1.85 |
| Crude fibre | 26.69 | 22.06 | 29.63 |
| Total ash | 7.40 | 5.86 | 8.36 |
| Nitrogen-free extract | 55.23 | 59.55 | 53.46 |
| Acid-insoluble ash | 2.84 | 1.71 | 3.52 |
| Neutral detergent fibre | 55.74 | 48.63 | 60.43 |
| Acid detergent fibre | 31.29 | 29.52 | 33.93 |

Chemical composition values are means of triplicate analyses of dried samples by the respective AOAC methods (AOAC 2005); nitrogen-free extract was calculated by difference. Ingredient proportions may not sum to 100 because of rounding.

In period 1, C1, C2, and C3 received R, HC, and HF, respectively. In period 2, they received HF, R, and HC, respectively; in period 3, they received HC, HF, and R, respectively. The HF ration consisted primarily of fresh Napier grass (*Cenchrus purpureus*) and chopped sorghum stems and leaves, whereas the HC ration primarily contained toor bran, wheat bran, and maize bran. Feed was offered twice daily at 07:00 and 16:00 h. No additional vitamin or mineral supplements were provided. Each experimental period comprised a seven-day dietary exposure, with faecal and blood samples collected on day 1 immediately after diet transition and on day 7. Feed offered and refused was recorded daily throughout each period.

Diet samples were dried and analysed in triplicate for DM, crude protein, ether extract, crude fibre, total ash, acid-insoluble ash, neutral detergent fibre, and acid detergent fibre by the respective AOAC methods (AOAC 2005), and nitrogen-free extract was calculated by difference. Samples were identified by experimental period, cow, diet, and sampling time. Dietary codes F1, F2, and F3 in the original sample identifiers corresponded to R, HC, and HF, respectively. Diet ingredient and nutrient compositions are provided in Table 2.

### 2.4 Feed intake

Feed offered and refused was weighed at each feeding throughout each experimental period, and as-fed intake was calculated as the amount offered minus the amount refused (Table S2). Intake was averaged within each cow and period, and the nine cow-period means were analysed with a linear model containing cow, period, and diet. Because body weight and the DM content of refusals were not recorded, dry-matter intake and intake residuals were not estimated.

### 2.5 Haematological Sampling and analysis

Blood was collected by the jugular veinpuncture into 6.0-mL tubes containing K_2_-EDTA tubes (BD Vacutainer, Franklin Lakes, NJ, USA). Tubes were inverted 8-10 times, maintained on ice, and analysed within 2 h using an automated veterinary haematology calibrated for bovine blood. Measured variables included total and differential leukocyte counts, erythrocyte count, haemoglobin concentration, haematocrit, mean corpuscular volume, mean corpuscular haemoglobin, mean corpuscular haemoglobin concentration, red cell distribution width, platelet count, and mean platelet volume. Differential leukocyte measurements were expressed as absolute counts and percentages. Results were interpreted with reference to published bovine haematological intervals (Fielder 2024; George et al. 2010; Roland et al. 2014; Wood and Quiroz-Rocha 2010).

### 2.6 Faecal Sampling and DNA Extraction

Faecal samples were collected directly from the rectum using sterile lubricated veterinary gloves on day 1 (W0) and day 7 (W1) of each experimental period. Approximately 50 g of material from the inner portion of each sample was transferred into sterile 50-mL polypropylene tubes, snap-frozen in liquid nitrogen, and stored at −80°C.

Microbial DNA was extracted from 250 mg of homogenized faeces using the QIAamp DNA Stool Mini Kit (Qiagen, Hilden, Germany). DNA integrity was assessed by 1.0% agarose-gel electrophoresis, and purity was evaluated using A_260_/A_280_ and A_260_/A_230_ ratios measured with a NanoDrop 2000 spectrophotometer (Thermo Fisher Scientific, Waltham, MA, USA). DNA concentration was determined using the Qubit dsDNA High Sensitivity Assay on a Qubit 4.0 Fluorometer (Invitrogen, Carlsbad, CA, USA). Extracts were stored at −20°C until library preparation.

### 2.7 Amplicon library preparation and sequencing

The V3–V4 region of the bacterial 16S rRNA gene was amplified using primers 341F (5′-CCTACGGGNGGCWGCAG-3′) and 805R (5′-GACTACHVGGGTATCTAATCC-3′); (Herlemann et al. 2011), incorporating Illumina adapter overhangs. Each 25-μL PCR reaction contained 12.5 μL of 2× KAPA HiFi HotStart ReadyMix, 0.5 μL of each primer (10 μM), 2.5 μL template DNA (approximately 10 ng), and 9.0 μL nuclease-free water.

Thermal cycling comprised initial denaturation at 95°C for 3 min; 25 cycles of 95°C for 30 s, 55°C for 30 s, and 72°C for 30 s; and final extension at 72°C for 5 min. Indexed libraries were purified, quantified using the Qubit dsDNA High Sensitivity Assay, and assessed for fragment size using an Agilent 2100 Bioanalyzer with the High Sensitivity DNA Kit (Agilent Technologies, Santa Clara, CA, USA). Sequencing was performed on an Illumina MiSeq platform (2 × 300 bp paired-end reads).

### 2.8 Bioinformatic processing

Demultiplexed paired-end FASTQ files were processed in QIIME 2 version 2024.10 (Bolyen et al. 2019). Primer sequences were removed with the trim-paired method of q2-cutadapt (Martin 2011). Denoising, dereplication, paired-end merging, and chimera removal (consensus method) were performed using DADA2 through the q2-dada2 plugin (Callahan et al. 2016). Forward and reverse reads were truncated at 275 and 190, respectively, and reads were also truncated at the first base with a quality score of 2 or less; reads with more than two expected errors were discarded, and a minimum overlap of 12 was required for merging.

### 2.9 Alpha and Beta Diversity Analysis

Rarefaction curves were generated using vegan::rarefy (Oksanen 2022) across 30 sequencing-depth intervals. For alpha-diversity analysis, the ASV table was rarefied to the depth of the lowest-depth retained sample (44,594 reads) using phyloseq::rarefy_even_depth with a random seed of 123 (McMurdie and Holmes 2013), and observed ASV richness, Chao1 richness (Chao 1984), Shannon diversity, and the Simpson index were calculated.

Bray-Curtis dissimilarities were calculated from non-rarefied relative-abundance data. Principal coordinates analysis was performed using ape::pcoa (Paradis and Schliep 2019), with cow-specific ellipses displayed for visualization. Community variation associated with experimental period, diet, and sampling time was evaluated using vegan::adonis2 (Anderson 2001) with 999 permutations. Homogeneity of multivariate dispersion among dietary groups was assessed using vegan::betadisper (Anderson 2006).

### 2.10 Taxonomic composition and core taxa

Taxonomy was assigned using a naïve Bayes classifier (Bokulich et al. 2018) trained on SILVA 138.2 SSU Ref NR99 reference sequences trimmed to the V3–V4 region amplified by primers 341F and 805R (Quast et al. 2013). ASVs assigned to chloroplasts, mitochondria, Archaea, or Eukaryota were excluded; ASVs classified only to the kingdom Bacteria were retained. One library, P1W1C2F2, retained fewer than 5,000 reads after denoising and was removed, leaving 17 faecal samples and 15,884 bacterial ASVs. Taxonomic composition was summarized at phylum and genus levels using phyloseq and tidyverse; for the composition plots, unclassified reads were excluded before recalculating relative abundances at the relevant rank. The *Bacillota*:*Bacteroidota* ratio was calculated for each sample.

Genera shared among diets and among cows were identified with ggVennDiagram after retaining, within each group, genera with a mean of at least five reads that were detected in at least 20% of samples. Group-level intersections were distinguished from sample-level prevalence when describing shared taxa.

### 2.11 Bioinformatics analysis

ASVs contributing at least 0.1% of all reads were retained, yielding 184 features. As a sensitivity analysis, a diet effect was tested with limma, edgeR, ANOVA, and DESeq2 within the DAtest framework (Love et al. 2014; Ritchie et al. 2015; Robinson et al. 2010; Russel et al. 2018), with sampling time, period, and cow as covariates. P-values were adjusted using the Benjamini–Hochberg procedure (Benjamini and Hochberg 1995), and ASVs with unadjusted p < 0.05 in at least two methods were classified as consensus signals.

Genus-level associations were evaluated using MaAsLin2 version 1.20.0 (Mallick et al. 2021). Genera with relative abundance ≥0.01% in at least 15% of samples were retained, and total-sum-scaled abundances were log-transformed. The model included diet, sampling time, and period as fixed effects and cow as a random intercept:

Genus abundance ∼ Diet + Sampling time + Period + (1 | Cow)

R, W0, and period 1 were used as reference categories. Benjamini–Hochberg adjustment was applied across all associations. Results with q < 0.25 were considered exploratory associations, and those with p < 0.05 but q ≥ 0.25 are reported as nominal; estimates are given as regression coefficients, standard errors, p-values, and q-values. Results were visualized using volcano and effect-size plots.

A genus-level co-occurrence network was constructed from centred log-ratio-transformed abundances across the 17 samples. Genera detected in at least 30% of samples were retained, yielding 75 genera. Pairwise Spearman correlations were calculated, and associations satisfying ∣ρ∣>0.30 and Benjamini–Hochberg-adjusted q <0.20 were retained.

Network visualization and calculation of degree and normalized betweenness centrality were performed using igraph and tidygraph. Taxa at or above the 90th percentile for both centrality measures were designated high-centrality taxa (Banerjee et al. 2018; Berry and Widder 2014; Faust and Raes 2012). Positive and negative associations were summarized within and between major phyla. Edges were interpreted as co-abundance patterns rather than direct evidence of syntrophy, competition, or keystone function.

Microbial functional potential was inferred from ASV sequences and abundances using PICRUSt2 version 2.6.2 (Douglas et al. 2020) with its default bacterial and archaeal reference databases. Sequences were aligned to the reference alignments with HMMER and placed into the reference phylogenies with SEPP. Abundances of Enzyme Commission (EC) gene families were predicted by hidden-state prediction implemented in castor after normalisation by predicted 16S rRNA gene copy number, and MetaCyc (Caspi et al. 2020) pathway abundances were inferred from EC abundances with MinPath (Ye and Doak 2009). ASVs with a nearest sequenced taxon index (NSTI) above 2 were excluded, and the abundance-weighted NSTI of each sample was used to describe the phylogenetic distance between the ASVs and the reference genomes.

Pathway abundances were converted to relative abundances, ordinated by principal component analysis of centred log-ratio-transformed values, and compared among diets with PERMANOVA on Bray–Curtis dissimilarities, with permutations restricted within cow (Anderson 2001). Pathways with a relative abundance of at least 0.01% in at least 15% of samples were tested with MaAsLin2 using the model described above, with Benjamini–Hochberg correction across pathways. Pathway names were taken from MetaCyc. All functional results were interpreted as predictions rather than measurements of metabolic activity or flux.

### 2.12 Statistical analysis

Alpha-diversity indices, the log-transformed *Bacillota*:*Bacteroidota* ratio, and haematological variables were analysed with linear models containing cow, period, diet, and sampling time as fixed effects, the standard analysis of a Latin square (Cochran and Cox 1957; Tempelman 2004); cow was fitted as a fixed blocking factor because a variance component cannot be estimated reliably from three animals. The diet × sampling-time interaction was tested by adding it to these models. For PERMANOVA, permutations were restricted within cow, and a second model included cow as a term. Because repeated samples from three cows are not independent and carry-over effects could not be estimated, all results were interpreted as exploratory.

Associations among dominant faecal bacterial phyla and haematological indices were explored using Spearman rank correlations with two-sided significance testing. Correlations were considered exploratory because observations originated from repeated sampling of a small number of cows. Statistical analyses and visualization were performed using R version 4.4.2 (R Core Team 2024) and Python version 3.11.

## 3. Results

### 3.1 Sequencing output and diversity analysis

Sequencing generated 16,829,417 raw read pairs from the 18 libraries (range 534,134–1,686,572 per library). After quality filtering, denoising, and chimera removal, the 17 retained libraries contained 1,503,146 reads (mean ± SD 88,420 ± 36,523 per sample; range 44,594–156,722). Library P1W1C2F2 (911,270 raw read pairs) retained fewer than 5,000 reads after denoising and was excluded. The final bacterial feature table contained 15,884 amplicon sequence variants (ASVs).

Rarefaction curves approached plateaus across the retained libraries (Fig. S1a), indicating diminishing gains in observed richness with increasing sequencing depth. Good’s coverage (Good 1953) exceeded 99.8% in every sample. No statistically significant differences in alpha diversity were detected among diets (Fig. S1b–e; Table 3): p = 0.13 for observed ASV richness, 0.27 for Chao1, 0.32 for Shannon, and 0.53 for Simpson, and no diet × sampling-time interaction was detected (p ≥ 0.56). Richness, however, differed among periods (p < 0.001), being higher in period 3 (1,494 ± 121 observed ASVs) than in periods 1 (1,034 ± 177) and 2 (1,013 ± 111); period 3 libraries were also the most deeply sequenced. Shannon and Simpson indices were not affected by period, sampling time, or cow (p ≥ 0.27).

**Table 3.** Alpha-diversity indices and *Bacillota-*to*-Bacteroidota* (F/B) stoichiometry across dietary treatments and weeks.

| **Group** | **n** | **Observed ASVs** | **Chao1** | **Shannon** | **Simpson** | ***Bacillota*: *Bacteroidota*** |
|---|---|---|---|---|---|---|
| R, W0 | 3 | 1,183 ± 245 | 1,331 ± 384 | 5.67 ± 0.15 | 0.9911 ± 0.0024 | 4.06 ± 2.31 |
| R, W1 | 3 | 1,067 ± 222 | 1,173 ± 243 | 4.87 ± 1.44 | 0.9239 ± 0.1176 | 12.17 ± 12.11 |
| HC, W0 | 3 | 1,163 ± 345 | 1,329 ± 476 | 5.36 ± 0.39 | 0.9836 ± 0.0040 | 7.73 ± 10.31 |
| HC, W1 | 2 | 1,154 ± 511 | 1,334 ± 672 | 5.21 ± 0.78 | 0.9697 ± 0.0326 | 7.00 ± 4.68 |
| HF, W0 | 3 | 1,279 ± 297 | 1,404 ± 401 | 5.76 ± 0.13 | 0.9912 ± 0.0004 | 3.28 ± 1.11 |
| HF, W1 | 3 | 1,274 ± 264 | 1,410 ± 371 | 5.84 ± 0.20 | 0.9926 ± 0.0017 | 5.82 ± 4.86 |
| p, diet |  | 0.13 | 0.27 | 0.32 | 0.53 | 0.37 |
| p, period |  | < 0.001 | < 0.001 | 0.27 | 0.39 | 0.009 |
| p, sampling time |  | 0.34 | 0.33 | 0.35 | 0.27 | 0.030 |
| p, cow |  | 0.87 | 0.96 | 0.69 | 0.66 | 0.20 |

Values are mean ± SD. Indices were calculated after rarefaction to 44,594 reads per sample. P values are from linear models with cow, period, diet, and sampling time as fixed effects (ratio log-transformed). Sample P1W1C2F2 was excluded. W0, start of period; W1, day 7.

### 3.2 Taxonomic Composition and Shared taxa

The faecal bacterial dataset comprised 19 phyla and 223 named genera. *Bacillota* (58.1 ± 15.0% of reads) and *Bacteroidota* (13.9 ± 6.5%) dominated every sample, and 27.5 ± 11.2% of reads could not be assigned to a phylum; among phylum-assigned reads, *Bacillota* and *Bacteroidota* together accounted for 99.3 ± 0.8% (Fig. 1a). *Actinomycetota* (0.4%), *Spirochaetota*, and *Verrucomicrobiota* (each < 0.1%) were the next most abundant phyla.

**Fig. 1.**
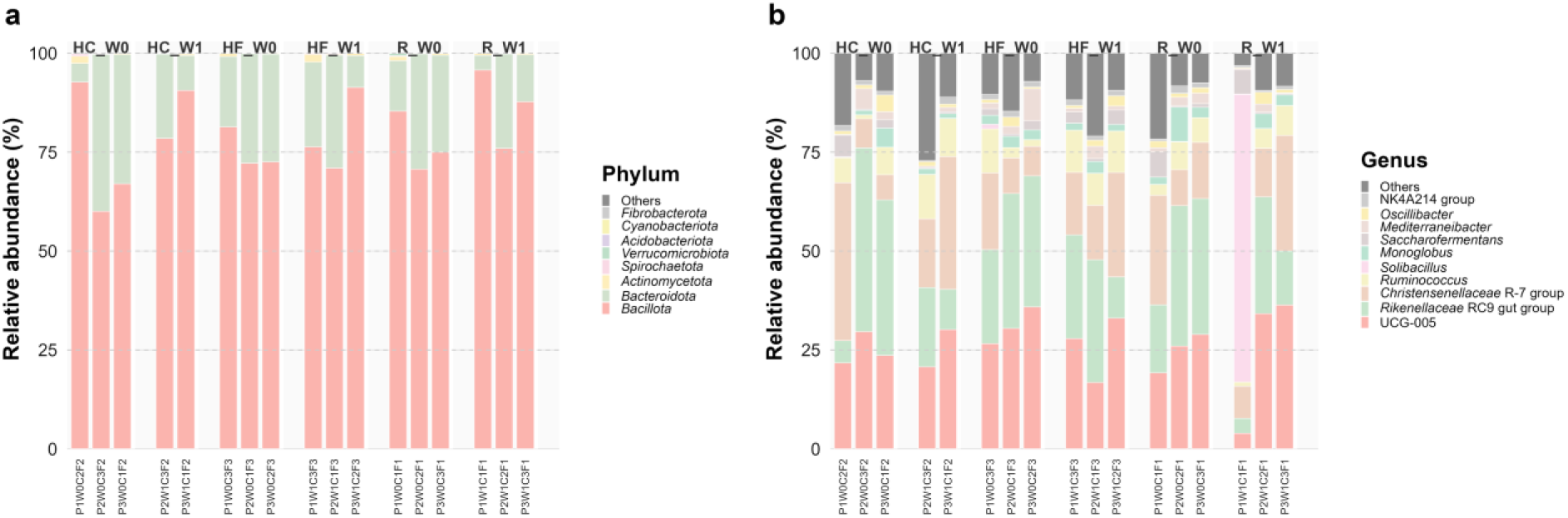
Relative abundance of bacterial phyla (**a**) and of the ten most abundant genera (**b**) in individual faecal samples of three Dangi cows fed regular (R), high-concentrate (HC), and high-forage (HF) diets, grouped by diet and sampling time. Reads without an assignment at the respective rank were excluded before percentages were calculated. Sample codes give period (P1– P3), sampling time (W0, start of period; W1, day 7), cow (C1–C3), and diet (F1, regular; F2, high concentrate; F3, high forage)

At genus level, 46.3% of reads were unclassified. The most abundant named genera were UCG-005 (13.6 ± 5.2% of reads), *Rikenellaceae* RC9 gut group (12.3 ± 6.3%), *Christensenellaceae* R-7 group (9.2 ± 5.6%) and, among genera present in every sample, *Ruminococcus* (3.3 ± 2.0%) (Fig. 1b; Fig. S2). *Solibacillus* accounted for 60% of reads in one sample (C1, R, W1) and less than 1% in all others; this sample had the lowest Shannon index (3.2).

The *Bacillota*:*Bacteroidota* ratio was highly variable (median 3.1 under HF, 3.7 under HC, and 4.9 under R; Table 3) and did not differ among diets (p = 0.37); it differed among periods (p = 0.009) and was higher at W1 than at W0 (p = 0.030). Of 77 genera that passed the prevalence filter in at least one dietary group, 51 (66%) were shared by the three diets, including the dominant genera listed above; five, six, and four genera were found only under R, HC, and HF, respectively (Fig. 2a). Similarly, 48 of 79 genera (61%) were shared by the three cows (Fig. 2b). Without the filter, 90 of the 223 named genera were detected under all three diets and 86 in all three cows, and 17 were present in every sample.

**Fig. 2.**
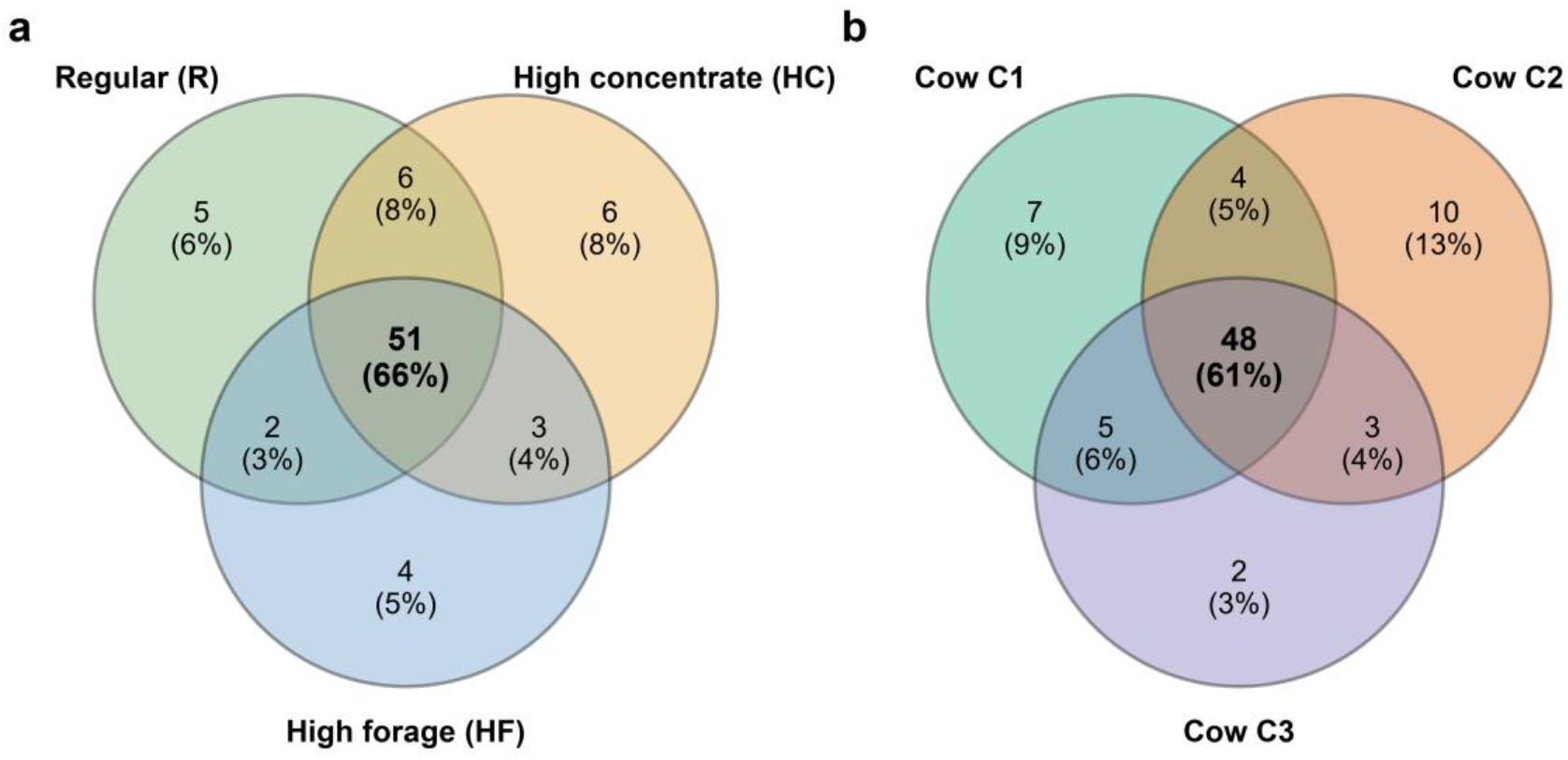
Numbers of bacterial genera shared among diets (**a**) and among cows (**b**). Within each group, genera with a mean of at least five reads that were detected in at least 20% of samples were retained**3.3 Community ordination and explained variation**Bray–Curtis PCoA showed partial clustering by animal identity, with samples from cow C2 separating along the second coordinate from those of cows C1 and C3 (Fig. 3a). The first and second coordinates explained 14.3% and 11.1% of community variation, respectively.

In PERMANOVA on relative abundances with permutations restricted within cow, experimental period was a significant source of Bray–Curtis dissimilarity (F = 1.48, R² = 17.2%, p = 0.001; Table 4), as was sampling time (F = 1.26, R² = 7.3%, p = 0.035), whereas diet was not (F = 0.99, R² = 11.6%, p = 0.195). When cow was added as a term, it explained 19.1% of the variation (p = 0.001; Fig. 3b), and diet remained non-significant (p = 0.169). Multivariate dispersion did not differ among diets (p = 0.29).

**Fig. 3.**
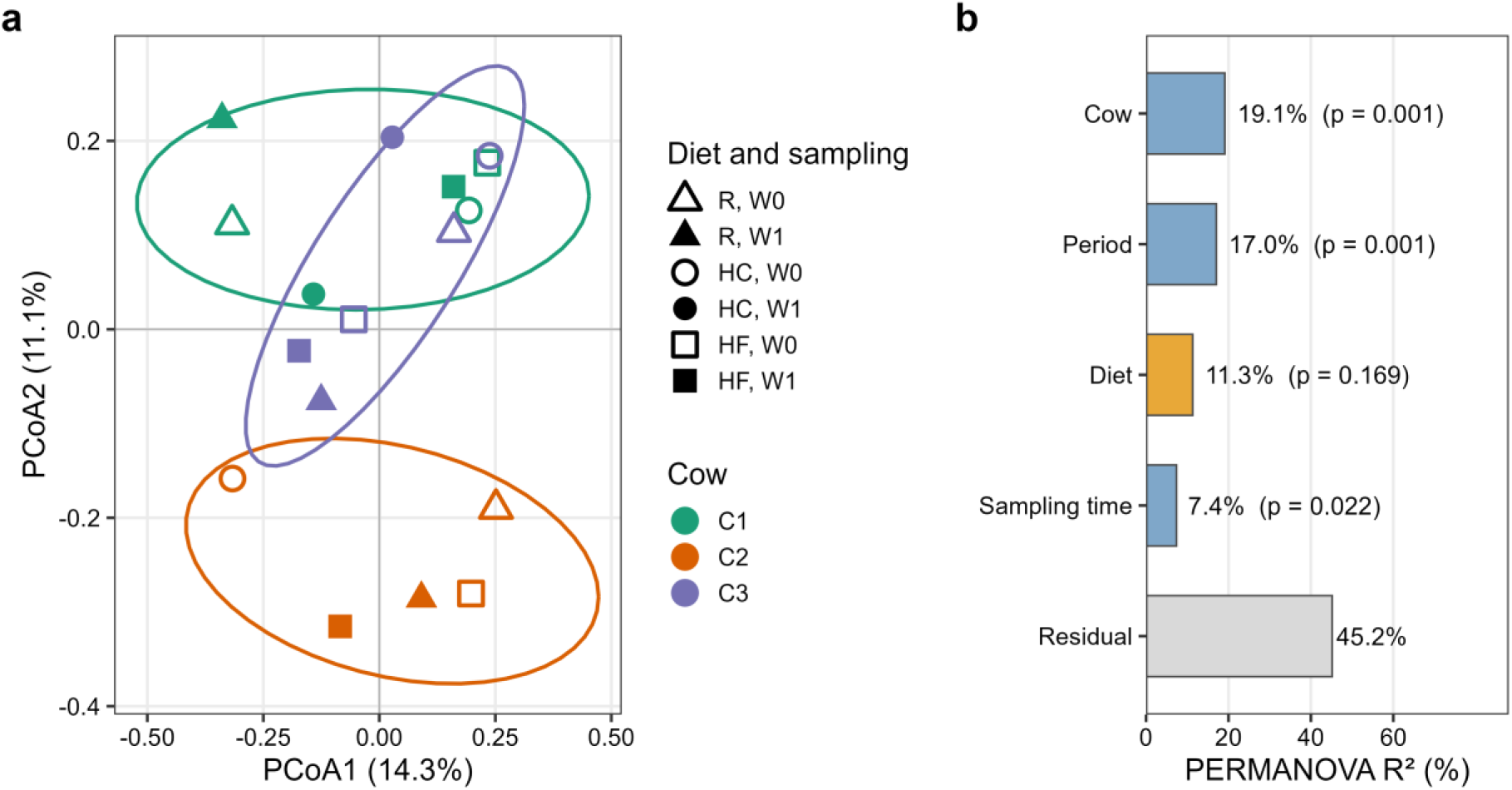
Faecal bacterial community structure. **a** Principal coordinates analysis of Bray–Curtis dissimilarities among faecal samples; colours indicate cows and symbols indicate diet and sampling time, and ellipses enclose approximately 73% of a bivariate normal distribution fitted to the samples of each cow. **b** Proportion of Bray–Curtis variation explained by cow, period, diet, and sampling time in PERMANOVA on relative abundances, with terms added sequentially (999 permutations)

**Table 4.**
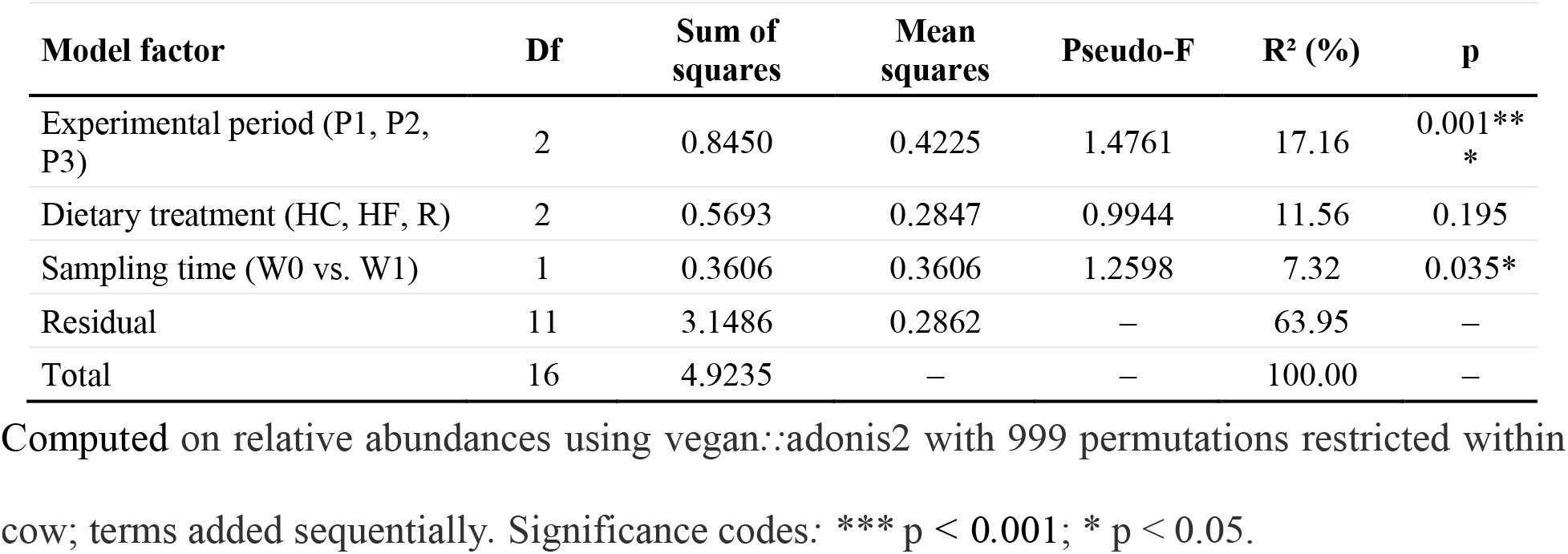
Permutational multivariate analysis of variance (PERMANOVA) partitioning Bray–Curtis community dissimilarity.

### 3.4 Differential abundance and mixed-effects association

MaAsLin2 tested 110 genera. After adjustment for period, sampling time, and cow, only *Phascolarctobacterium* was associated with diet at q < 0.25: it was more abundant under HC than under R (coefficient 3.09 ± 0.95, p = 0.010, q = 0.23) and nominally also under HF (2.24 ± 0.89, p = 0.033, q = 0.30) (Table 5; Fig. 4a). Eleven further diet associations had p < 0.05 but q ≥ 0.26; *Lachnospira* were each detected in six or fewer of the 17 samples. Mean relative abundance of *Phascolarctobacterium* was 0.98 ± 1.49% under HC, 0.34 ± 0.48% under HF, and 0.05 ± 0.06% under R, with the highest value (3.6%) in a single HC sample (Fig. 4b).

**Fig. 4.**
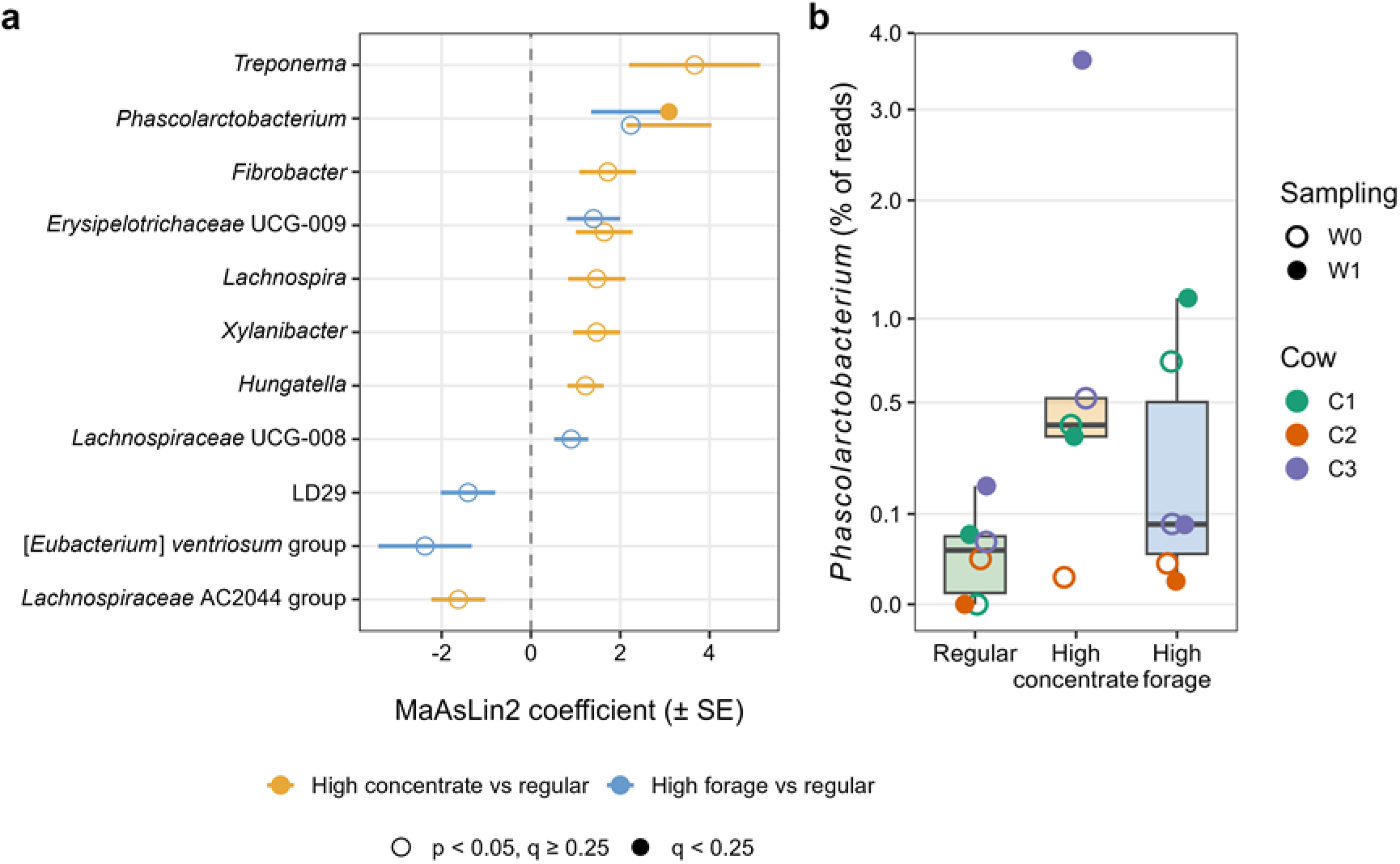
Genus-level associations with diet. **a** MaAsLin2 coefficients (± SE) of genera associated with the high-concentrate or high-forage diet relative to the regular diet at p < 0.05, from models with diet, sampling time, and period as fixed effects and cow as a random intercept; filled symbols indicate q < 0.25. **b** Relative abundance of Phascolarctobacterium (square-root scale) by diet; points show individual samples coloured by cow (open, W0; filled, W1)

**Table 5.** Genus-level associations with diet or sampling time at unadjusted p < 0.05 in MaAsLin2 mixed-effects models.

| **Genus** | **Contrast** | **Coefficient ± SE** | **Samples detected (of 17)** | **p** | **q** |
|---|---|---|---|---|---|
| *Phascolarctobacterium* | HC vs R | 3.09 ± 0.95 | 15 | 0.010 | 0.23 |
| *Hungatella* | HC vs R | 1.22 ± 0.41 | 4 | 0.015 | 0.26 |
| *Xylanibacter* | HC vs R | 1.47 ± 0.53 | 5 | 0.018 | 0.29 |
| *Fibrobacter* | HC vs R | 1.72 ± 0.64 | 3 | 0.024 | 0.30 |
| *Lachnospiraceae* AC2044 group | HC vs R | −1.63 ± 0.61 | 13 | 0.024 | 0.30 |
| *Erysipelotrichaceae* UCG-009 | HC vs R | 1.64 ± 0.63 | 12 | 0.025 | 0.30 |
| *Treponema* | HC vs R | 3.67 ± 1.47 | 14 | 0.033 | 0.30 |
| *Lachnospira* | HC vs R | 1.47 ± 0.64 | 6 | 0.042 | 0.34 |
| *Phascolarctobacterium* | HF vs R | 2.24 ± 0.89 | 15 | 0.033 | 0.30 |
| *Erysipelotrichaceae* UCG-009 | HF vs R | 1.40 ± 0.60 | 12 | 0.039 | 0.33 |
| *Lachnospiraceae* UCG-008 | HF vs R | 0.90 ± 0.38 | 3 | 0.044 | 0.35 |
| LD29 | HF vs R | −1.41 ± 0.61 | 8 | 0.046 | 0.35 |
| [*Eubacterium*] *ventriosum* group | HF vs R | −2.37 ± 1.05 | 4 | 0.050 | 0.36 |
| *Bacteroides* | W1 vs W0 | −1.19 ± 0.41 | 17 | 0.017 | 0.29 |
| *Rikenellaceae* RC9 gut group | W1 vs W0 | −0.97 ± 0.36 | 17 | 0.025 | 0.30 |
| *Lachnospiraceae* NK3A20 group | W1 vs W0 | −1.54 ± 0.60 | 15 | 0.029 | 0.30 |
| *Sediminibacterium* | W1 vs W0 | −0.94 ± 0.38 | 4 | 0.033 | 0.30 |
| *Candidatus* Soleaferrea | W1 vs W0 | −2.05 ± 0.82 | 10 | 0.033 | 0.30 |
| *Mediterraneibacter* | W1 vs W0 | −1.41 ± 0.59 | 17 | 0.036 | 0.31 |
| *Thermoactinomyces* | W1 vs W0 | 1.23 ± 0.53 | 6 | 0.046 | 0.35 |

Coefficients are from linear mixed models of log-transformed relative abundance with diet, sampling time, and period as fixed effects and cow as a random intercept; q values are Benjamini–Hochberg adjusted across all 550 terms. Period associations are shown in Fig. 5b. R, regular diet; HC, high-concentrate diet; HF, high-forage diet; W0, start of period; W1, day 7.

Across all model terms, period was associated with more genera than diet or sampling time (Fig. 5a): 23 of 220 period terms, involving 16 genera, reached q < 0.25, compared with one of 330 diet and sampling-time terms (Fig. 5b). Twelve of these genera were less abundant in period 2 than in period 1, six of them also in period 3; they included the spore-forming *Bacillus*, *Lysinibacillus*, *Terribacillus*, and *Weizmannia*, the actinomycete *Saccharopolyspora*, and *Saccharofermentans*, *Streptococcus*, and *Berryella*. Four genera were more abundant in period 2: *Bacteroides*, *Rikenellaceae* RC9 gut group, UCG-002, and *Phascolarctobacterium* (coefficient 3.79 ± 0.95, q = 0.13). Seven genera differed nominally between W1 and W0 (p < 0.05, q ≥ 0.29); six, including *Bacteroides*, *Rikenellaceae* RC9 gut group, and *Mediterraneibacter*, were less abundant at W1, and *Thermoactinomyces* was more abundant (Table 5).

**Fig. 5.**
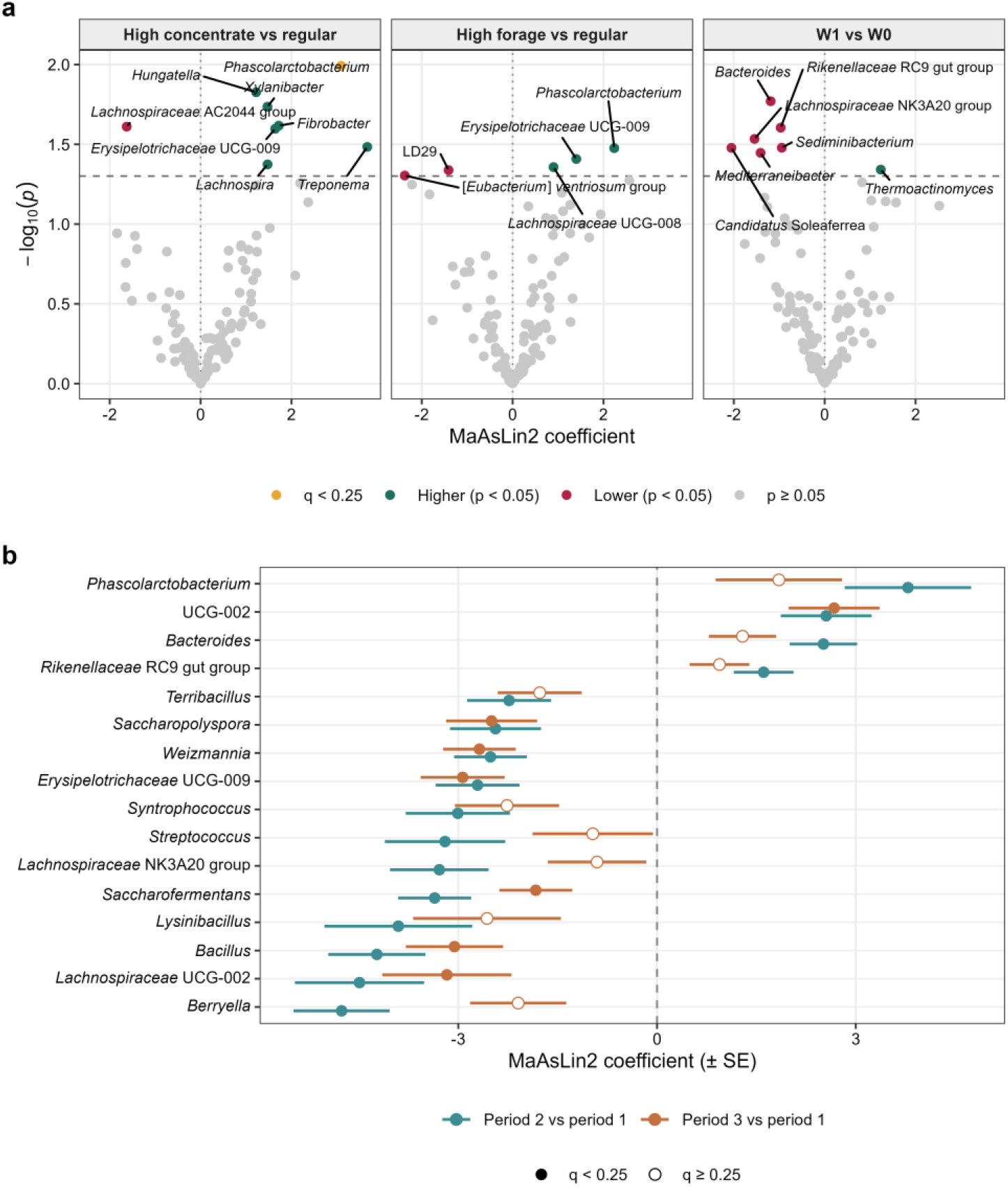
All genus-level MaAsLin2 associations. **a** Model coefficients plotted against −log_10_(p) for the 110 genera tested, for the high-concentrate and high-forage diets relative to the regular diet and for W1 relative to W0; the dashed line marks p = 0.05, and genera with p < 0.05 are labelled. **b** Coefficients (± SE) for period 2 and period 3 relative to period 1 of the 16 genera associated with period at q < 0.25; filled symbols indicate q < 0.25. Models included diet, sampling time, and period as fixed effects and cow as a random intercept.

In the ASV-level sensitivity analysis, 23 of 184 ASVs had unadjusted p < 0.05 for diet in at least one method (17 with edgeR, seven with DESeq2, six with ANOVA, and two with limma), none had an adjusted p below 0.05 (smallest 0.22), and six were supported by two or more methods: two each assigned to UCG-005 and *Christensenellaceae* R-7 group, one to [*Eubacterium*] *xylanophilum* group, and one to an unclassified *Lachnospiraceae* (Fig. S3). None was assigned to *Phascolarctobacterium*.

### 3.5 Association network

Among the 75 genera detected in at least 30% of samples, 87 correlations met the thresholds (45 positive and 42 negative), linking 54 genera (Fig. S4). The most connected genera were the dominant ones: *Rikenellaceae* RC9 gut group (12 correlations), UCG-005 (11), *Monoglobus*, and *Bacteroides* (nine each). Four genera were at or above the 90th percentile for both degree and betweenness: *Rikenellaceae* RC9 gut group, UCG-005, *Terribacillus*, and *Berryella*. With 17 non-independent samples, these correlations describe co-abundance rather than direct interactions.

### 3.6 Predicted functional potential

The abundance-weighted NSTI was 0.12 ± 0.03 (range 0.04–0.15), and 279 of the 473 predicted MetaCyc pathways passed the prevalence filter. Predicted pathway profiles differed among periods (PERMANOVA R² = 26.3%, p = 0.002) but not among diets (R² = 4.9%, p = 0.99) or sampling times (R² = 7.8%, p = 0.19), and samples grouped by period rather than by diet in the principal component analysis (Fig. 6a). Similarly, MaAsLin2 associated 213 pathway terms with period at q < 0.25, compared with 28 with sampling time and 24 with diet. The diet terms (p ≤ 0.043, q = 0.07–0.24) involved 19 pathways (Table 6; Fig. 6b; Table S3). Under HC, 18 pathways were predicted to be more abundant than under R, including D-xylose degradation IV (coefficient 1.99 ± 0.45, q = 0.07), the pentose phosphate pathway, the superpathway of glucose and xylose degradation, and five menaquinol or 1,4-dihydroxy-6-naphthoate biosynthesis pathways, and one (L-arginine degradation XIII) was less abundant; five of these pathways were also more abundant under HF. Pyruvate fermentation to propanoate I, succinate fermentation to butanoate, and starch degradation III did not differ among diets (p ≥ 0.35).

**Fig. 6.**
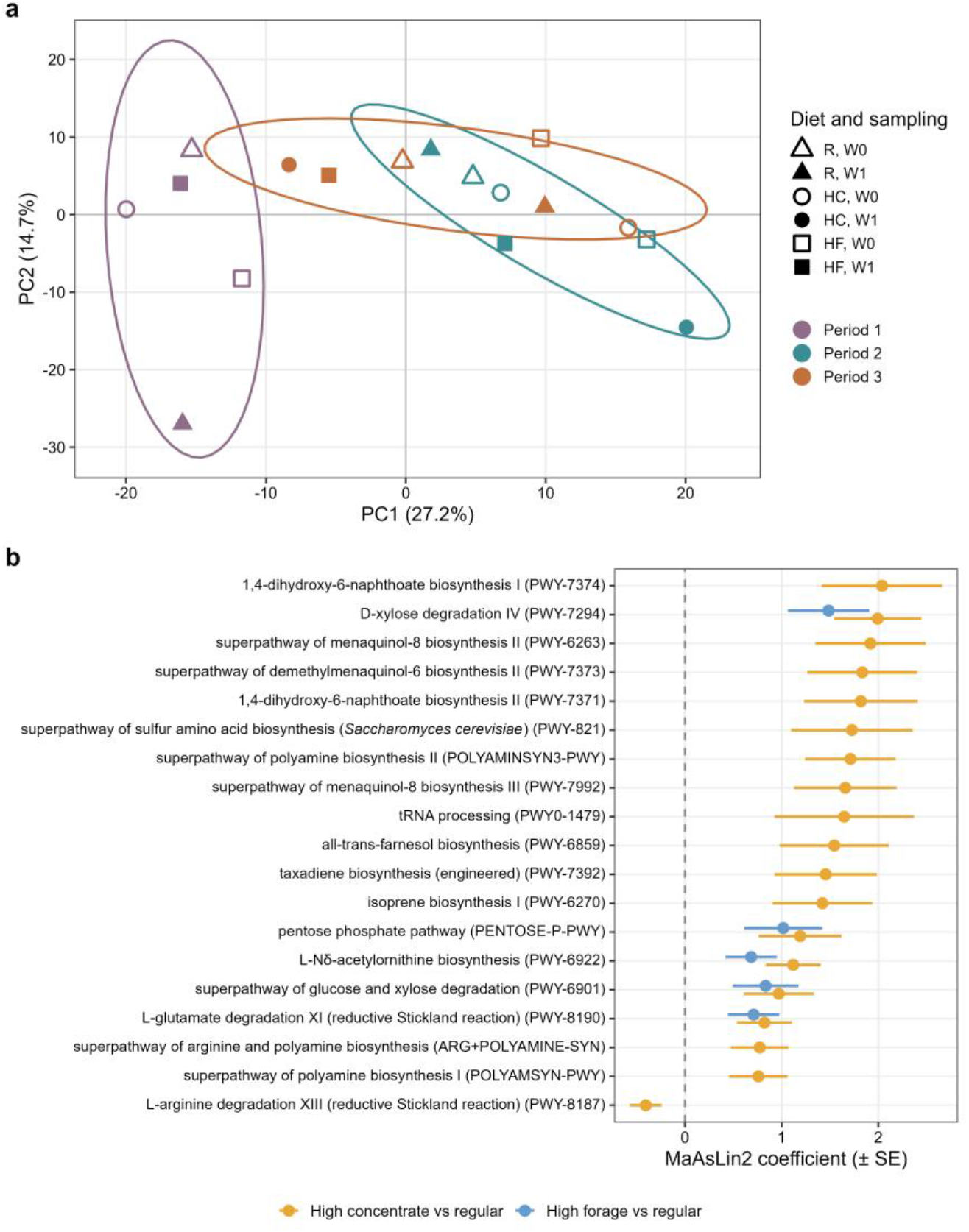
Predicted functional potential of the faecal bacterial communities (PICRUSt2). **a** Principal component analysis of centred log-ratio-transformed MetaCyc pathway abundances; colours indicate period and symbols indicate diet and sampling time, and ellipses enclose approximately 73% of a bivariate normal distribution fitted to each period. **b** MaAsLin2 coefficients (± SE) of the 19 pathways associated with the high-concentrate or high-forage diet relative to the regular diet (p < 0.05; all q < 0.25)

**Table 6.** MetaCyc pathways predicted by PICRUSt2 that were associated with diet.

| **MetaCyc ID** | **Pathway** | **Contrast** | **Coefficient ± SE** | **p** | **q** |
|---|---|---|---|---|---|
| **PWY-7294** | D-xylose degradation IV | HC vs R | 1.99 ± 0.45 | 0.002 | 0.07 |
| **PWY-6922** | L-Nδ-acetylornithine biosynthesis | HC vs R | 1.12 ± 0.28 | 0.003 | 0.08 |
| **POLYAMINSYN3-PWY** | superpathway of polyamine biosynthesis II | HC vs R | 1.71 ± 0.47 | 0.005 | 0.09 |
| **PWY-6263** | superpathway of menaquinol-8 biosynthesis II | HC vs R | 1.92 ± 0.57 | 0.008 | 0.12 |
| **PWY-7374** | 1,4-dihydroxy-6-naphthoate biosynthesis I | HC vs R | 2.04 ± 0.62 | 0.010 | 0.12 |
| **PWY-7373** | superpathway of demethylmenaquinol-6 biosynthesis II | HC vs R | 1.83 ± 0.57 | 0.010 | 0.12 |
| **PWY-7992** | superpathway of menaquinol-8 biosynthesis III | HC vs R | 1.66 ± 0.53 | 0.012 | 0.14 |
| **PWY-7371** | 1,4-dihydroxy-6-naphthoate biosynthesis II | HC vs R | 1.82 ± 0.59 | 0.013 | 0.14 |
| **PWY-8190** | L-glutamate degradation XI (reductive Stickland reaction) | HC vs R | 0.82 ± 0.28 | 0.017 | 0.15 |
| **PENTOSE-P-PWY** | pentose phosphate pathway | HC vs R | 1.19 ± 0.43 | 0.018 | 0.16 |
| **PWY-6901** | superpathway of glucose and xylose degradation | HC vs R | 0.97 ± 0.36 | 0.021 | 0.17 |
| **PWY-6270** | isoprene biosynthesis I | HC vs R | 1.42 ± 0.52 | 0.022 | 0.17 |
| **PWY-821** | superpathway of sulfur amino acid biosynthesis (*Saccharomyces cerevisiae*) | HC vs R | 1.73 ± 0.63 | 0.022 | 0.17 |
| **PWY-7392** | taxadiene biosynthesis (engineered) | HC vs R | 1.45 ± 0.53 | 0.023 | 0.17 |
| **PWY-6859** | all-trans-farnesol biosynthesis | HC vs R | 1.54 ± 0.56 | 0.023 | 0.17 |
| **ARG+POLYAMINE-SYN** | superpathway of arginine and polyamine biosynthesis | HC vs R | 0.77 ± 0.30 | 0.030 | 0.20 |
| **POLYAMSYN-PWY** | superpathway of polyamine biosynthesis I | HC vs R | 0.76 ± 0.30 | 0.032 | 0.21 |
| **PWY-8187** | L-arginine degradation XIII (reductive Stickland reaction) | HC vs R | -0.40 ± 0.16 | 0.036 | 0.22 |
| **PWY0-1479** | tRNA processing | HC vs R | 1.65 ± 0.72 | 0.043 | 0.24 |
| **PWY-7294** | D-xylose degradation IV | HF vs R | 1.49 ± 0.42 | 0.006 | 0.10 |
| **PWY-8190** | L-glutamate degradation XI (reductive Stickland reaction) | HF vs R | 0.71 ± 0.27 | 0.025 | 0.19 |
| **PENTOSE-P-PWY** | pentose phosphate pathway | HF vs R | 1.02 ± 0.40 | 0.029 | 0.20 |
| **PWY-6922** | L-Nδ-acetylornithine biosynthesis | HF vs R | 0.68 ± 0.27 | 0.030 | 0.20 |
| **PWY-6901** | superpathway of glucose and xylose degradation | HF vs R | 0.83 ± 0.34 | 0.032 | 0.21 |

Coefficients are from MaAsLin2 linear mixed models of log-transformed relative abundance with diet, sampling time, and period as fixed effects and cow as a random intercept; q values are Benjamini–Hochberg adjusted across all 1,395 terms (279 pathways). Mean relative abundances by diet are given in Table S3. HC vs R, high-concentrate vs regular diet; HF vs R, high-forage vs regular diet.

### 3.7 Haematological findings

Cohort means were within the reference intervals (Table 7), although individual values lay above the upper limit for monocytes (7 of 15 samples), mean corpuscular volume (8 of 15), haematocrit (3 of 15), and total leukocytes (2 of 15), and three platelet counts were below the lower limit. No variable differed among diets (p ≥ 0.47). Of 140 Spearman correlations between phylum relative abundances and blood-cell counts, nine had p < 0.05 and none remained after false-discovery-rate correction (smallest q = 0.11); most involved phyla with a mean relative abundance below 0.1%.

**Table 7.** Haematological variables of three Dangi cows fed regular (R), high-concentrate (HC), and high-forage (HF) diets.

| **Variable** | **Reference interval** | **All samples (n = 15)** | **R (n = 5)** | **HC (n = 5)** | **HF (n = 5)** | **p, diet** |
|---|---|---|---|---|---|---|
| **Leukocytes (× 10<sup>9</sup>/L)** | 4.0–12.0 | 8.11 ± 2.44 | 8.91 ± 3.19 | 7.35 ± 1.72 | 8.07 ± 2.48 | 0.85 |
| **Neutrophils (× 10<sup>9</sup>/L)** | 0.6–4.0 | 2.23 ± 1.02 | 2.40 ± 1.45 | 2.09 ± 0.84 | 2.20 ± 0.89 | 0.98 |
| **Lymphocytes (× 10<sup>9</sup>/L)** | 2.5–7.5 | 4.20 ± 1.09 | 4.31 ± 1.49 | 4.03 ± 1.00 | 4.27 ± 0.93 | 0.95 |
| **Monocytes (× 10<sup>9</sup>/L)** | 0–0.9 | 0.80 ± 0.39 | 0.94 ± 0.32 | 0.65 ± 0.16 | 0.80 ± 0.60 | 0.52 |
| **Eosinophils (× 10<sup>9</sup>/L)** | 0.0–2.4 | 0.39 ± 0.17 | 0.45 ± 0.11 | 0.42 ± 0.20 | 0.31 ± 0.18 | 0.47 |
| **Erythrocytes (× 10<sup>12</sup>/L)** | 5.0–10.0 | 6.79 ± 0.74 | 6.52 ± 0.65 | 6.88 ± 0.79 | 6.95 ± 0.87 | 0.82 |
| **Haemoglobin (g/dL)** | 8.0–15.0 | 13.2 ± 1.4 | 13.1 ± 1.6 | 13.3 ± 1.1 | 13.2 ± 1.9 | 0.89 |
| **Haematocrit (L/L)** | 0.24–0.46 | 0.41 ± 0.05 | 0.40 ± 0.07 | 0.41 ± 0.06 | 0.40 ± 0.04 | 0.89 |
| **Mean corpuscular volume (fL)** | 40–60 | 59.6 ± 4.2 | 61.3 ± 4.9 | 59.7 ± 3.5 | 57.8 ± 4.2 | 0.49 |
| **Platelets (× 10<sup>9</sup>/L)** | 100–800 | 128 ± 39 | 142 ± 60 | 117 ± 28 | 124 ± 26 | 0.63 |

Values are mean ± SD. P values are from linear models with cow, period, diet, and sampling time as fixed effects. Blood was not collected at W0 of period 1. Reference intervals are those of the Merck Veterinary Manual (Fielder 2024).

### 3.8 Feed intake

As-fed intake averaged 13.5 ± 2.9 kg/day across the nine cow-period combinations, and 30 ± 14% of the feed offered was refused (Table S2; Fig. S5). Intake differed among cows (p = 0.022), mainly because cow C2 refused less feed than cows C1 and C3, but did not differ detectably among diets (p = 0.061) or periods (p ≥ 0.26).

## 4. Discussion

In this pilot study of three Dangi cows, 7-day changes in forage-to-concentrate ratio were not accompanied by detectable differences in faecal bacterial richness, evenness, or Bray–Curtis community structure. Period and cow each explained more community variation than diet, and two thirds of the prevalent genera were shared by all three diets. These observations agree with reports that the bovine gastrointestinal microbiota retains a recurring set of taxa across diets and locations, with host as well as diet contributing to community variation (Henderson et al. 2015; Holman and Gzyl 2019). They do not show that the Dangi faecal community is unusually stable or resilient: with three animals, one excluded library, and 7-day periods, the study could detect only large effects, and a list of shared genera is a cohort-specific description rather than a breed characteristic.

The dominance of *Bacillota* and *Bacteroidota*, and of UCG-005, *Rikenellaceae* RC9 gut group, and *Christensenellaceae* R-7 group, matches descriptions of the faecal microbiota of taurine cattle (Holman and Gzyl 2019; Kim et al. 2014; Mao et al. 2015). The *Bacillota*:*Bacteroidota* ratio varied widely within diets and was related to period and sampling time rather than to diet, so it was not informative as a dietary indicator here. About one quarter of reads could not be assigned to a phylum and almost half lacked a genus name, which limits taxonomic interpretation.

The period effect deserves caution. Richness was higher and libraries were deeper in period 3, and period is confounded with calendar time, possible differences in sample processing or sequencing batch, and any carry-over from the preceding diet; these sources cannot be separated in a single Latin square (Tempelman 2004). In MaAsLin2, period was associated with 16 genera against one for diet. Most were less abundant after period 1, and several of them, such as *Bacillus*, *Lysinibacillus*, *Weizmannia*, and *Saccharopolyspora*, are aerobic or spore-forming organisms that are more likely to be ingested with feed, bedding, or soil than to be resident in the hindgut, which points to changing environmental exposure during the trial rather than to a dietary response. *Phascolarctobacterium* was also more abundant in period 2 than in period 1, so its association with the high-concentrate diet, although estimated after adjustment for period, needs confirmation in a design with more replication of each diet within period. The smaller difference between W0 and W1 samples, irrespective of diet, mainly lower abundances of *Bacteroides*, *Rikenellaceae* RC9 gut group, and *Mediterraneibacter* at W1, indicates short-term temporal variation; because W0 samples were taken at the diet change, dietary effects could be expressed mainly in W1 samples, which reduces the information available for dietary comparisons.

After adjustment for cow, period, and sampling time, only *Phascolarctobacterium* was associated with diet at the exploratory false-discovery threshold. Its higher abundance under the high-concentrate diet is biologically plausible, because members of this genus use succinate and convert it to propionate (Watanabe et al. 2012), and more fermentable carbohydrate reaches the hindgut when concentrate intake rises (Gressley et al. 2011; Huntington 1997). However, the genus was also nominally more abundant under the high-forage diet, the largest value came from one sample, no *Phascolarctobacterium* ASV was supported in the ASV-level analysis, and starch flow, succinate, and volatile fatty acids were not measured. The other candidate genera were detected in few samples. We therefore regard *Phascolarctobacterium* as a candidate for testing rather than as a marker of concentrate feeding.

Predicted functional profiles followed the taxonomic results: they were structured by period rather than diet, and the diet associations were few and exploratory. The higher predicted abundance of xylose-degradation and pentose phosphate pathways under the high-concentrate diet, which contained more bran, is consistent with greater delivery of arabinoxylan-rich fibre to the hindgut (Flint et al. 2008). Pathways of propionate formation did not differ among diets, however, so the predictions do not indicate increased succinate-to-propionate metabolism alongside the higher abundance of *Phascolarctobacterium*. These results are inferences from 16S rRNA gene sequences: the mean NSTI of 0.12 indicates moderate distance to the nearest reference genomes, and some pathway names, such as taxadiene biosynthesis, reflect enzymes shared with pathways not expected in gut bacteria (Douglas et al. 2020). Shotgun metagenomic, metatranscriptomic, or metabolite measurements would be needed to confirm them.

Haematological means were within reference intervals and did not differ among diets, but several individual monocyte and leukocyte counts were above the upper limits irrespective of diet. A complete blood count cannot exclude subclinical inflammation, which would require acute-phase proteins, endotoxin-related markers, and gastrointestinal pH (Plaizier et al. 2008; Roland et al. 2014). The data therefore give no indication of a diet-related haematological disturbance but do not show that high-concentrate feeding was without effect.

Refusals were substantial and varied more among cows than among diets. Because the rations were offered in fixed as-fed amounts and neither body weight nor the DM content of refusals was recorded, dry-matter intake and feed efficiency could not be assessed, and the associations between gut bacteria and residual feed intake reported in taurine cattle (Myer et al. 2015; Shabat et al. 2016) could not be examined in these cows.

The main limitation is the number of animals. Repeated sampling does not replace biological replication, a Latin square with three cows leaves few degrees of freedom, and carry-over could not be tested. Feeding periods of 7 days are short relative to the adaptation periods normally used in ruminant nutrition, so longer exposure might produce changes that were not apparent here. Faeces represent luminal material leaving the hindgut and not ruminal or mucosa-associated communities, and amplicon sequencing provides relative abundances without information on bacterial load or activity. Fermentation end products were not measured.

In conclusion, in three Dangi cows short-term changes in forage-to-concentrate ratio were not accompanied by detectable shifts in faecal bacterial diversity or overall community structure; animal and period accounted for more variation than diet, and only *Phascolarctobacterium* showed an exploratory association with high-concentrate feeding. Confirmation will require more animals, longer feeding periods with defined washout, measurements of faecal starch, pH, and volatile fatty acids, and analyses that model cow, period, and sequence.

## Acknowledgements

The authors gratefully acknowledge the staff of the Large Animal Experimental Facility at the BRIC-National Institute of Animal Biotechnology (NIAB), Hyderabad, India, for their expert assistance with daily animal management, feeding administration, and veterinary care.

## Statements and Declarations

### Author contributions

Yash Pal conceived, designed, and supervised the study. Yash Pal, Tapan Khatua and Soham Majumdar handled the animals, administered the diets, collected faecal and blood samples, and extracted DNA. Soham Majumdar processed the sequence data. Soham Majumdar, Tapan Khatua, and Yash Pal performed the statistical analyses. Yash Pal, Soham Majumdar, and Tapaja Mandal wrote the first draft, and all authors revised and approved the final manuscript.

### Data availability

The 16S rRNA gene amplicon sequencing data and the other datasets generated and analysed during the current study are available with the corresponding author on request.

### Ethics approval

The animal experiment was approved by the Institutional Animal Ethics Committee of the National Institute of Animal Biotechnology, Hyderabad, India (approval no. IAEC/NIAB/2024/24/YP), and was conducted in accordance with the guidelines of the Committee for Control and Supervision of Experiments on Animals (CPCSEA), Government of India.

### Consent to participate and consent to publish

Not applicable.

### Authors Approval

All authors have seen and approved the manuscript, and that it hasn’t been accepted or published elsewhere.

## References

Anderson MJ (2001) A new method for non-parametric multivariate analysis of variance. Austral Ecol 26:32–46. 10.1111/j.1442-9993.2001.01070.pp.x

Anderson MJ (2006) Distance-based tests for homogeneity of multivariate dispersions. Biometrics 62:245–253. 10.1111/j.1541-0420.2005.00440.x

AOAC (2005) Official methods of analysis, 18th edn. AOAC International, Gaithersburg

Banerjee S, Schlaeppi K, van der Heijden MGA (2018) Keystone taxa as drivers of microbiome structure and functioning. Nat Rev Microbiol 16:567–576. 10.1038/s41579-018-0024-1

Benjamini Y, Hochberg Y (1995) Controlling the false discovery rate: a practical and powerful approach to multiple testing. J R Stat Soc Series B Stat Methodol 57:289–300. 10.1111/j.2517-6161.1995.tb02031.x

Berry D, Widder S (2014) Deciphering microbial interactions and detecting keystone species with co-occurrence networks. Front Microbiol 5:219. 10.3389/fmicb.2014.00219

Bokulich NA, Kaehler BD, Rideout JR, Dillon M, Bolyen E, Knight R, Huttley GA, Caporaso JG (2018) Optimizing taxonomic classification of marker-gene amplicon sequences with QIIME 2’s q2-feature-classifier plugin. Microbiome 6:90. 10.1186/s40168-018-0470-z

Bolyen E, Rideout JR, Dillon MR et al (2019) Reproducible, interactive, scalable and extensible microbiome data science using QIIME 2. Nat Biotechnol 37:852–857. 10.1038/s41587-019-0209-9

Brooke CG, Najafi N, Dykier KC, Hess M (2019) *Prevotella copri*, a potential indicator for high feed efficiency in western steers. Anim Sci J 90:696–701. 10.1111/asj.13197

Callahan BJ, McMurdie PJ, Rosen MJ, Han AW, Johnson AJA, Holmes SP (2016) DADA2: high-resolution sample inference from Illumina amplicon data. Nat Methods 13:581–583. 10.1038/nmeth.3869

Carberry CA, Kenny DA, Han S, McCabe MS, Waters SM (2012) Effect of phenotypic residual feed intake and dietary forage content on the rumen microbial community of beef cattle. Appl Environ Microbiol 78:4949–4958. 10.1128/AEM.07759-11

Caspi R, Billington R, Keseler IM et al (2020) The MetaCyc database of metabolic pathways and enzymes – a 2019 update. Nucleic Acids Res 48:D445–D453. 10.1093/nar/gkz862

Chao A (1984) Nonparametric estimation of the number of classes in a population. Scand J Stat 11:265–270

Clemmons BA, Martino C, Powers JB et al (2019) Rumen bacteria and serum metabolites predictive of feed efficiency phenotypes in beef cattle. Sci Rep 9:19265. 10.1038/s41598-019-55978-y

Cochran WG, Cox GM (1957) Experimental designs, 2nd edn. Wiley, New York

Douglas GM, Maffei VJ, Zaneveld JR et al (2020) PICRUSt2 for prediction of metagenome functions. Nat Biotechnol 38:685–688. 10.1038/s41587-020-0548-6

Faust K, Raes J (2012) Microbial interactions: from networks to models. Nat Rev Microbiol 10:538–550. 10.1038/nrmicro2832

Fielder SE (2024) Hematology reference ranges. Merck Veterinary Manual, Merck & Co., Inc., Rahway, NJ. https://www.merckvetmanual.com/special-subjects/reference-guides/hematologic-reference-ranges. Accessed 20 November 2026

Flint HJ, Bayer EA, Rincon MT, Lamed R, White BA (2008) Polysaccharide utilization by gut bacteria: potential for new insights from genomic analysis. Nat Rev Microbiol 6:121–131. 10.1038/nrmicro1817

George JW, Snipes J, Lane VM (2010) Comparison of bovine hematology reference intervals from 1957 to 2006. Vet Clin Pathol 39:138–148. 10.1111/j.1939-165X.2009.00208.x

Good IJ (1953) The population frequencies of species and the estimation of population parameters. Biometrika 40:237–264. 10.1093/biomet/40.3-4.237

Gressley TF, Hall MB, Armentano LE (2011) Ruminant Nutrition Symposium: productivity, digestion, and health responses to hindgut acidosis in ruminants. J Anim Sci 89:1120–1130. 10.2527/jas.2010-3460

Henderson G, Cox F, Ganesh S et al (2015) Rumen microbial community composition varies with diet and host, but a core microbiome is found across a wide geographical range. Sci Rep 5:14567. 10.1038/srep14567

Herlemann DPR, Labrenz M, Jürgens K, Bertilsson S, Waniek JJ, Andersson AF (2011) Transitions in bacterial communities along the 2000 km salinity gradient of the Baltic Sea. ISME J 5:1571–1579. 10.1038/ismej.2011.41

Holman DB, Gzyl KE (2019) A meta-analysis of the bovine gastrointestinal tract microbiota. FEMS Microbiol Ecol 95:fiz072. 10.1093/femsec/fiz072

Huntington GB (1997) Starch utilization by ruminants: from basics to the bunk. J Anim Sci 75:852–867. 10.2527/1997.753852x

ICAR (2013) Nutrient requirements of cattle and buffalo. Indian Council of Agricultural Research, New Delhi

Kim M, Kim J, Kuehn LA et al (2014) Investigation of bacterial diversity in the feces of cattle fed different diets. J Anim Sci 92:683–694. 10.2527/jas.2013-6841

Love MI, Huber W, Anders S (2014) Moderated estimation of fold change and dispersion for RNA-seq data with DESeq2. Genome Biol 15:550. 10.1186/s13059-014-0550-8

Mallick H, Rahnavard A, McIver LJ et al (2021) Multivariable association discovery in population-scale meta-omics studies. PLoS Comput Biol 17:e1009442. 10.1371/journal.pcbi.1009442

Mao S, Zhang M, Liu J, Zhu W (2015) Characterising the bacterial microbiota across the gastrointestinal tracts of dairy cattle: membership and potential function. Sci Rep 5:16116. 10.1038/srep16116

Martin M (2011) Cutadapt removes adapter sequences from high-throughput sequencing reads. EMBnet J 17:10–12. 10.14806/ej.17.1.200

McMurdie PJ, Holmes S (2013) phyloseq: an R package for reproducible interactive analysis and graphics of microbiome census data. PLoS One 8:e61217. 10.1371/journal.pone.0061217

Michelland RJ, Monteils V, Zened A et al (2009) Spatial and temporal variations of the bacterial community in the bovine digestive tract. J Appl Microbiol 107:1642–1650. 10.1111/j.1365-2672.2009.04346.x

Myer PR, Wells JE, Smith TPL, Kuehn LA, Freetly HC (2015) Microbial community profiles of the colon from steers differing in feed efficiency. SpringerPlus 4:454. 10.1186/s40064-015-1201-6

Oksanen J (2022) Vegan: ecological diversity. R package vignette (vegan version 2.6-2). https://cran.r-project.org/web/packages/vegan/vignettes/diversity-vegan.pdf. Accessed 30 November 2026

Paradis E, Schliep K (2019) ape 5.0: an environment for modern phylogenetics and evolutionary analyses in R. Bioinformatics 35:526–528. 10.1093/bioinformatics/bty633

Plaizier JC, Krause DO, Gozho GN, McBride BW (2008) Subacute ruminal acidosis in dairy cows: the physiological causes, incidence and consequences. Vet J 176:21–31. 10.1016/j.tvjl.2007.12.016

Plaizier JC, Li S, Tun HM, Khafipour E (2017) Nutritional models of experimentally-induced subacute ruminal acidosis (SARA) differ in their impact on rumen and hindgut bacterial communities in dairy cows. Front Microbiol 7:2128. 10.3389/fmicb.2016.02128

Quast C, Pruesse E, Yilmaz P et al (2013) The SILVA ribosomal RNA gene database project: improved data processing and web-based tools. Nucleic Acids Res 41:D590–D596. 10.1093/nar/gks1219

R Core Team (2024) R: a language and environment for statistical computing. R Foundation for Statistical Computing, Vienna. https://www.R-project.org/. Accessed 20 November 2026

Ritchie ME, Phipson B, Wu D, Hu Y, Law CW, Shi W, Smyth GK (2015) limma powers differential expression analyses for RNA-sequencing and microarray studies. Nucleic Acids Res 43:e47. 10.1093/nar/gkv007

Robinson MD, McCarthy DJ, Smyth GK (2010) edgeR: a Bioconductor package for differential expression analysis of digital gene expression data. Bioinformatics 26:139–140. 10.1093/bioinformatics/btp616

Roland L, Drillich M, Iwersen M (2014) Hematology as a diagnostic tool in bovine medicine. J Vet Diagn Invest 26:592–598. 10.1177/1040638714546490

Russel J, Thorsen J, Brejnrod AD, Bisgaard H, Sørensen SJ, Burmølle M (2018) DAtest: a framework for choosing differential abundance or expression method. bioRxiv 241802. 10.1101/241802

Russell JB, Rychlik JL (2001) Factors that alter rumen microbial ecology. Science 292:1119–1122. 10.1126/science.1058830

Shabat SKB, Sasson G, Doron-Faigenboim A et al (2016) Specific microbiome-dependent mechanisms underlie the energy harvest efficiency of ruminants. ISME J 10:2958–2972. 10.1038/ismej.2016.62

Tempelman RJ (2004) Experimental design and statistical methods for classical and bioequivalence hypothesis testing with an application to dairy nutrition studies. J Anim Sci 82(E-Suppl):E162–E172. 10.2527/2004.8213_supplE162x

Watanabe Y, Nagai F, Morotomi M (2012) Characterization of *Phascolarctobacterium succinatutens* sp. nov., an asaccharolytic, succinate-utilizing bacterium isolated from human feces. Appl Environ Microbiol 78:511–518. 10.1128/AEM.06035-11

Wood D, Quiroz-Rocha GF (2010) Normal hematology of cattle. In: Weiss DJ, Wardrop KJ (eds) Schalm’s veterinary hematology, 6th edn. Wiley-Blackwell, Ames, pp 829–835

Ye Y, Doak TG (2009) A parsimony approach to biological pathway reconstruction/inference for genomes and metagenomes. PLoS Comput Biol 5:e1000465. 10.1371/journal.pcbi.1000465

