## Supplementary file for "Impact of Short-Term Dietary Transitions on Faecal Bacterial Communities in Indigenous Dangi Cattle"

*Corresponding author: Yash Pal (yash@niab.org.in)


### Contents


Table S1. Feed offered to each cow per day under each diet (as fed)

Table S2. Feed offered, refusals, and as-fed intake by diet, period, and cow

Table S3. MetaCyc pathways predicted by PICRUSt2 with $p < 0.05$ for diet

Fig. S1. Sequencing depth and alpha diversity

Fig. S2. Heat map of the 25 most abundant genera

Fig. S3. ASV-level differential-abundance sensitivity analysis

Fig. S4. Genus co-abundance network

Fig. S5. As-fed feed intake

**Table S1.** Feed offered to each cow per day under each diet (kg, as fed)

| Ingredient | Regular (R) | High concentrate (HC) | High forage (HF) |
| --- | --- | --- | --- |
| Napier grass (*Cenchrus purpureus*), fresh | 9.0 | 5.5 | 12.0 |
| Chopped sorghum stems and leaves (kutti) | 5.5 | 2.5 | 7.0 |
| Toor bran | 1.5 | 3.0 | 1.0 |
| Wheat bran | 1.5 | 3.0 | 1.0 |
| Maize bran | 1.5 | 3.0 | 1.0 |
| Total | 19.0 | 17.0 | 22.0 |

Amounts from the feeding records; each ration was offered in two equal meals at 07:00 and 16:00 h. Ingredient and chemical composition on a dry-matter basis are given in Table 2 of the main text.

**Table S2.** Feed offered, refusals, and as-fed intake by diet, period, and cow

| Effect | Level | Feedings | Offered (kg/day) | Refused (kg/day) | Intake (kg/day) | Refused (% of offered) |
| --- | --- | --- | --- | --- | --- | --- |
| Diet | R | 41 | 19.0 | 4.7 ± 2.9 | 14.3 ± 2.9 | 25 ± 15 |
| | HC | 41 | 17.0 | 5.4 ± 2.7 | 11.6 ± 2.7 | 32 ± 16 |
| | HF | 41 | 22.0 | 7.4 ± 3.0 | 14.6 ± 3.0 | 33 ± 14 |

| | | | | | | |
|---|---|---|---|---|---|---|
| Period | 1 | 39 | 19.3 | 5.9 ± 2.9 | 13.4 ± 1.1 | 30 ± 12 |
| | 2 | 42 | 19.3 | 5.5 ± 4.2 | 13.8 ± 3.3 | 28 ± 19 |
| | 3 | 42 | 19.3 | 6.0 ± 2.0 | 13.3 ± 4.5 | 32 ± 15 |
| Cow | C1 | 41 | 19.3 | 8.2 ± 1.5 | 11.1 ± 1.9 | 43 ± 6 |
| | C2 | 41 | 19.3 | 2.7 ± 1.3 | 16.6 ± 2.0 | 14 ± 6 |
| | C3 | 41 | 19.3 | 6.5 ± 1.5 | 12.8 ± 1.0 | 33 ± 4 |
| p, diet | | | | 0.084 | 0.061 | 0.086 |
| p, period | | | | 0.70 | 0.70 | 0.26 |
| p, cow | | | | 0.022 | 0.022 | 0.009 |

Values are means ± SD of cow-period means ($n = 3$ per level); the amount offered was fixed for each diet. Feedings, number of refusal records. As-fed intake was calculated for each feeding as the weight offered minus the weight refused. P values are from a linear model with cow, period, and diet as fixed effects fitted to the nine cow-period means. Dry-matter intake could not be calculated because the DM content of refusals was not measured.

**Table S3.** MetaCyc pathways predicted by PICRUSt2 with $p < 0.05$ for diet in MaAsLin2

| MetaCyc ID | Pathway | Contrast | R (%) | HC (%) | HF (%) |
|---|---|---|---|---|---|
| PWY-7294 | D-xylose degradation IV | HC vs R | 0.003 ± 0.003 | 0.017 ± 0.016 | 0.011 ± 0.007 |

| | | | | | |
|---|---|---|---|---|---|
| PWY-6922 | L-Nδ-acetylornithine biosynthesis | HC vs R | 0.029 ± 0.023 | 0.055 ± 0.037 | 0.049 ± 0.034 |
| POLYAMINSYN3-PWY | superpathway of polyamine biosynthesis II | HC vs R | 0.017 ± 0.019 | 0.041 ± 0.037 | 0.028 ± 0.019 |
| PWY-6263 | superpathway of menaquinol-8 biosynthesis II | HC vs R | 0.006 ± 0.003 | 0.037 ± 0.045 | 0.017 ± 0.020 |
| PWY-7374 | 1,4-dihydroxy-6-naphthoate biosynthesis I | HC vs R | 0.003 ± 0.001 | 0.021 ± 0.028 | 0.008 ± 0.010 |
| PWY-7373 | superpathway of demethylmenaquinol-6 biosynthesis II | HC vs R | 0.003 ± 0.002 | 0.017 ± 0.023 | 0.007 ± 0.008 |
| PWY-7992 | superpathway of menaquinol-8 biosynthesis III | HC vs R | 0.008 ± 0.003 | 0.036 ± 0.042 | 0.017 ± 0.019 |
| PWY-7371 | 1,4-dihydroxy-6-naphthoate biosynthesis II | HC vs R | 0.003 ± 0.001 | 0.017 ± 0.023 | 0.007 ± 0.008 |
| PWY-8190 | L-glutamate degradation XI (reductive Stickland reaction) | HC vs R | 0.017 ± 0.008 | 0.030 ± 0.013 | 0.026 ± 0.003 |
| PENTOSE-P-PWY | pentose phosphate pathway | HC vs R | 0.047 ± 0.024 | 0.101 ± 0.058 | 0.098 ± 0.052 |

| | | | | | |
|---|---|---|---|---|---|
| PWY-6901 | superpathway of glucose and xylose degradation | HC vs R | 0.084 ± 0.034 | 0.158 ± 0.079 | 0.154 ± 0.064 |
| PWY-6270 | isoprene biosynthesis I | HC vs R | 0.054 ± 0.041 | 0.138 ± 0.110 | 0.111 ± 0.073 |
| PWY-821 | superpathway of sulfur amino acid biosynthesis (*Saccharomyces cerevisiae*) | HC vs R | 0.024 ± 0.027 | 0.055 ± 0.039 | 0.036 ± 0.024 |
| PWY-7392 | taxadiene biosynthesis (engineered) | HC vs R | 0.041 ± 0.031 | 0.110 ± 0.092 | 0.086 ± 0.058 |
| PWY-6859 | all-trans-farnesol biosynthesis | HC vs R | 0.014 ± 0.011 | 0.043 ± 0.041 | 0.032 ± 0.023 |
| ARG+POLYAMINE-SYN | superpathway of arginine and polyamine biosynthesis | HC vs R | 0.091 ± 0.060 | 0.143 ± 0.072 | 0.122 ± 0.067 |
| POLYAMSYN-PWY | superpathway of polyamine biosynthesis I | HC vs R | 0.056 ± 0.042 | 0.083 ± 0.049 | 0.069 ± 0.041 |
| PWY-8187 | L-arginine degradation XIII (reductive Stickland reaction) | HC vs R | 0.433 ± 0.083 | 0.333 ± 0.083 | 0.423 ± 0.042 |
| PWY0-1479 | tRNA processing | HC vs R | 0.003 ± 0.004 | 0.007 ± 0.009 | 0.004 ± 0.005 |
| PWY-7294 | D-xylose degradation IV | HF vs R | 0.003 ± 0.003 | 0.017 ± 0.016 | 0.011 ± 0.007 |

| | | | | | |
|---|---|---|---|---|---|
| PWY-8190 | L-glutamate degradation XI (reductive Stickland reaction) | HF vs R | 0.017 ± 0.008 | 0.030 ± 0.013 | 0.026 ± 0.003 |
| PENTOSE-P-PWY | pentose phosphate pathway | HF vs R | 0.047 ± 0.024 | 0.101 ± 0.058 | 0.098 ± 0.052 |
| PWY-6922 | L-Nδ-acetylornithine biosynthesis | HF vs R | 0.029 ± 0.023 | 0.055 ± 0.037 | 0.049 ± 0.034 |
| PWY-6901 | superpathway of glucose and xylose degradation | HF vs R | 0.084 ± 0.034 | 0.158 ± 0.079 | 0.154 ± 0.064 |

Values are mean predicted relative abundance (% of all predicted pathway abundance) ± SD by diet (R and HF, $n = 6$; HC, $n = 5$). Pathways and contrasts are those in Table 6 (MaAsLin2, $p < 0.05$). MaAsLin2 results for all 279 tested pathways and the predicted abundances of all 473 pathways in each sample are provided with the analysis files.

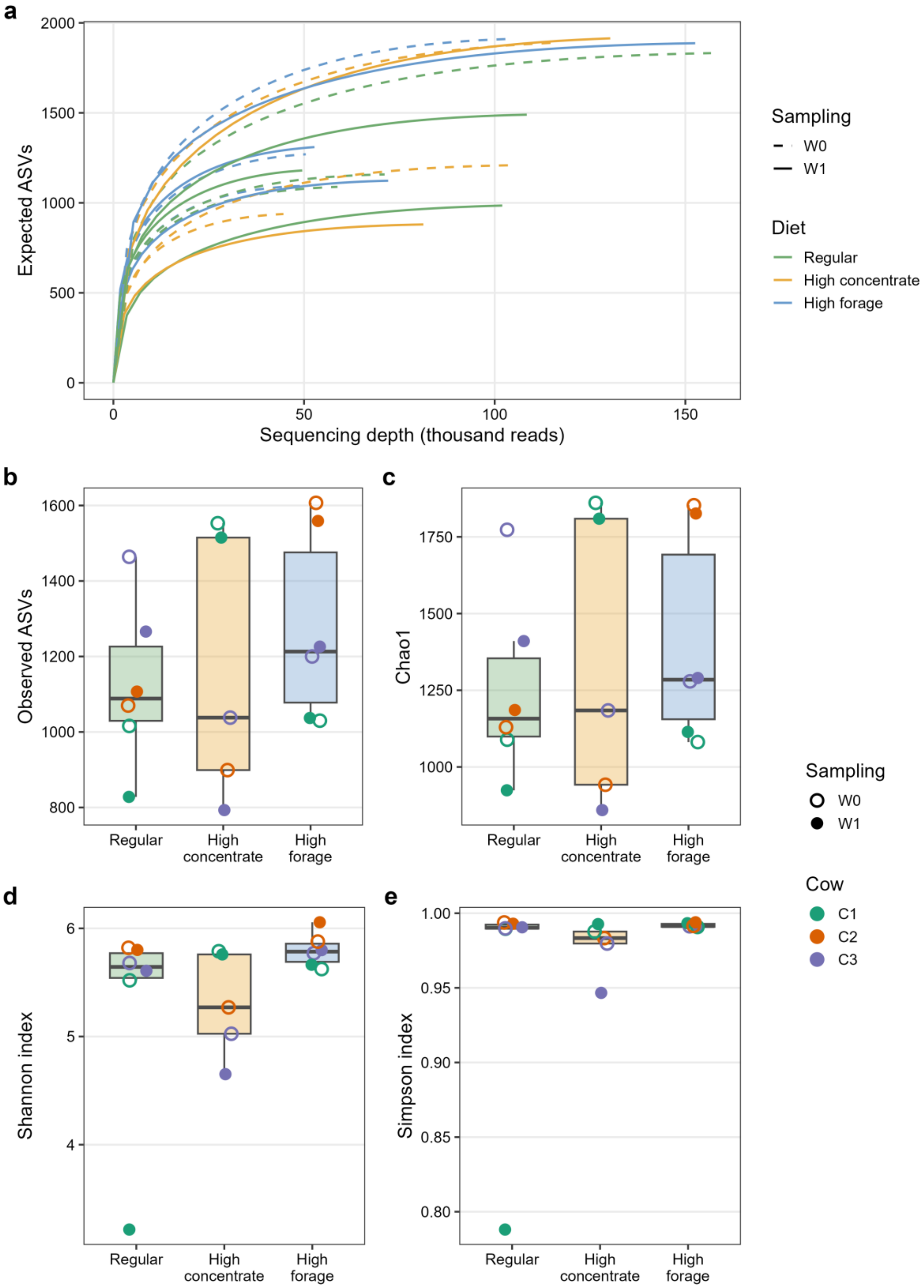


a
Expected ASVs
2000
1500
1000
500
0
0
50
100
150
Sequencing depth (thousand reads)
Sampling
W0
W1
Diet
Regular
High concentrate
High forage
b
Observed ASVs
1600
1400
1200
1000
800
Regular
High concentrate
High forage
c
Chao1
1750
1500
1250
1000
Regular
High concentrate
High forage
Sampling
W0
W1
Cow
C1
C2
C3
d
Shannon index
6
5
4
Regular
High concentrate
High forage
e
Simpson index
1.00
0.95
0.90
0.85
0.80
Regular
High concentrate
High forage

**Fig. S1** Sequencing depth and alpha diversity of the faecal bacterial communities. **a** Rarefaction curves of the 17 retained libraries, coloured by diet (dashed lines, W0; solid lines, W1). **b** Observed amplicon sequence variants (ASVs), **c** Chao1, **d** Shannon, and **e** Simpson indices after rarefaction to 44,594 reads; boxes show medians and interquartile ranges, and points show individual samples coloured by cow (open, W0; filled, W1). No index differed among diets (Table 3).

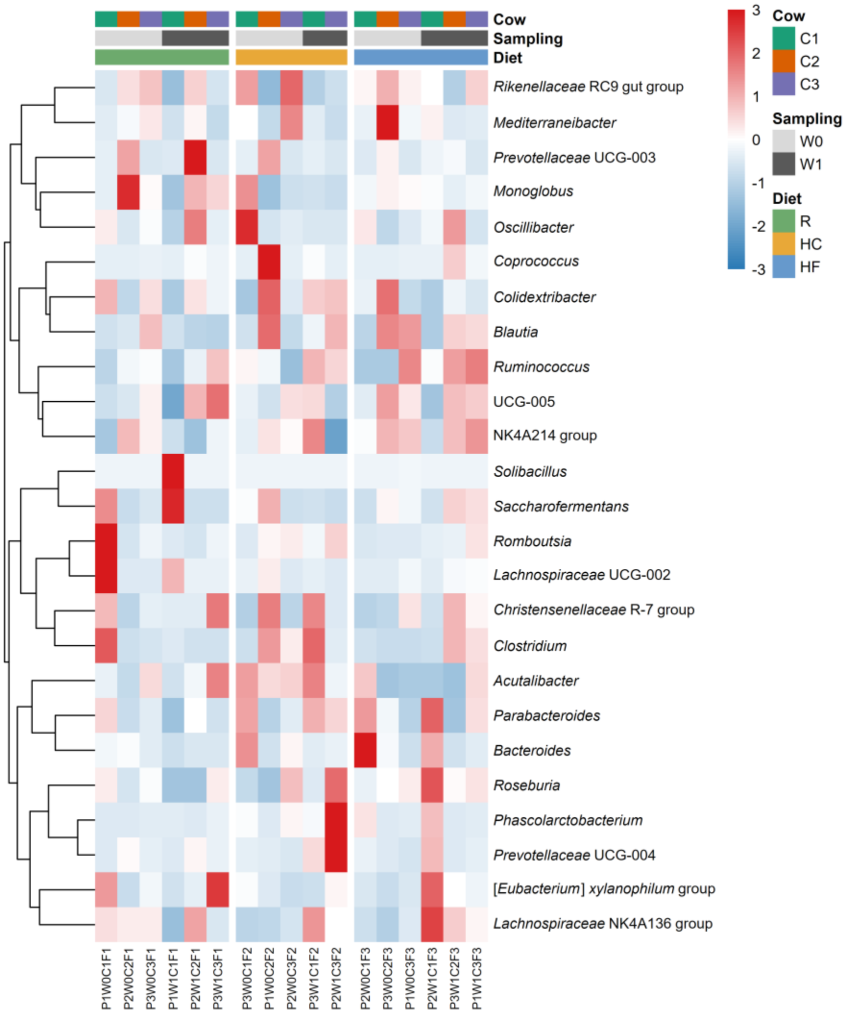



**Fig. S2** Row-standardised relative abundance of the 25 most abundant named genera in the 17 faecal samples, with hierarchical clustering of genera. Samples are ordered by diet, sampling time, and cow, as shown by the column annotations

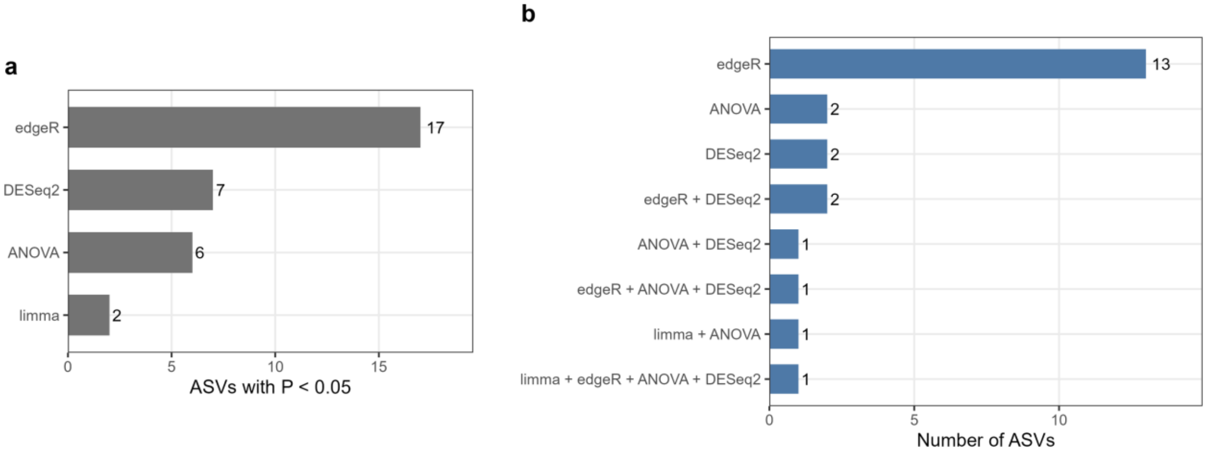


**Fig. S3** Amplicon sequence variants with unadjusted $p < 0.05$ for diet in four differential-abundance methods (limma, edgeR, ANOVA, and DESeq2) fitted with sampling time, period, and cow as covariates. **a** Number per method. **b** Number per combination of methods

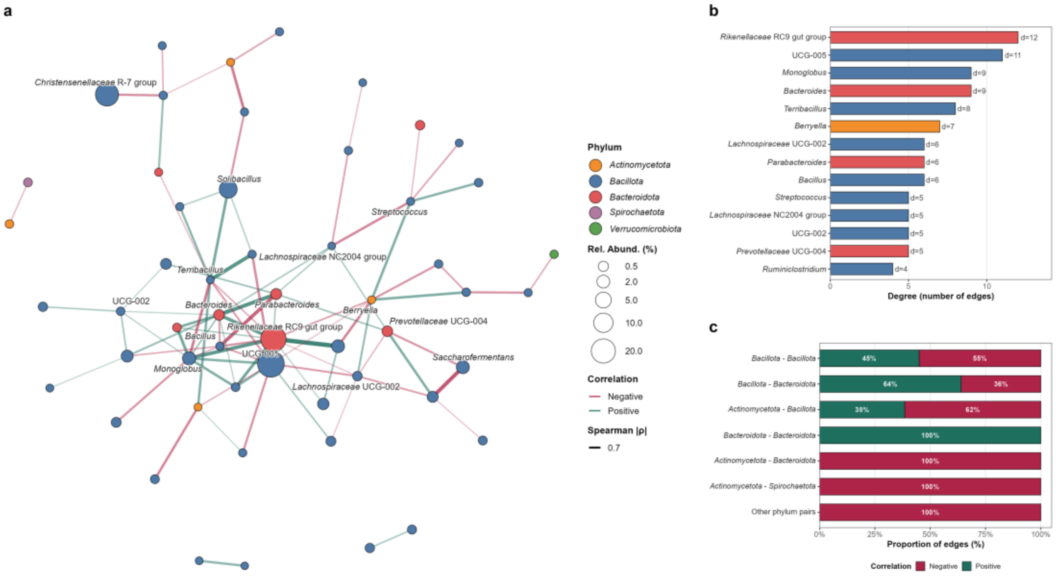


**Fig. S4** Co-abundance among genera detected in at least 30% of samples. **a** Spearman correlation of centred log-ratio-transformed abundances with $|\rho| > 0.30$ and $q < 0.20$; node size is proportional to relative abundance and node colour indicates phylum. **b** Genera with the largest numbers of correlations. **c** Proportions of positive and negative correlations by phylum pair.

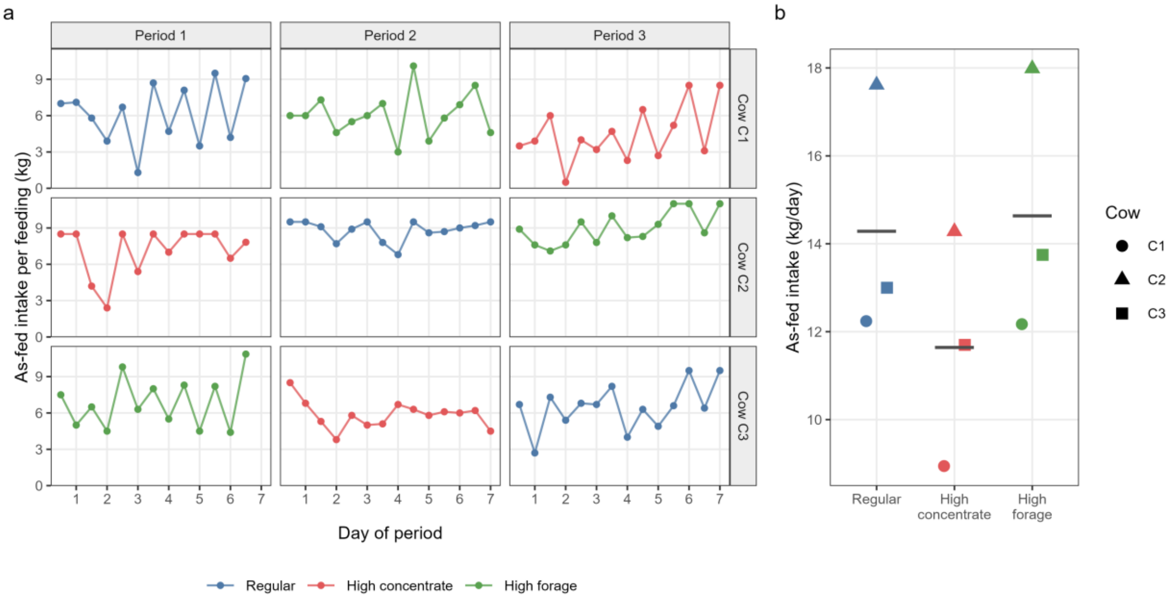


**Fig. S5** As-fed feed intake of the three cows. **a** Intake at each feeding (feed offered minus refusals) by period, coloured by diet. **b** Mean daily intake of each cow under each diet; horizontal bars show diet means.
